# Post-drought recovery reveals hidden population differentiation and trait decoupling in a widespread continental conifer

**DOI:** 10.64898/2026.12.02.770934

**Authors:** Ali Baghdadi, Lahcen Benomar, Steeve Pepin, Julie Godbout, Jean Bousquet, Mebarek Lamara

## Abstract

Climate change is expected to increase the frequency and severity of drought events across boreal forests, raising critical questions about the capacity of tree populations to withstand and recover from water limitation under increasingly variable thermal conditions. Although population responses to drought are commonly evaluated during peak stress, substantially less is known about how post-drought recovery contributes to resilience and reveals population differentiation in drought responses. We evaluated drought resistance, recovery, and resilience in ten white spruce populations spanning a broad latitudinal gradient and exposed to contrasting temperature and water regimes under controlled greenhouse conditions. Physiological traits were assessed during the stress phase and subsequent short- and long-term recovery, together with post-stress structural growth. We observed that water regime strongly affected physiological performance, while significant Temperature × Water interactions for net photosynthesis (*A*ₙ), stomatal conductance (*g*ₛ), carbon use efficiency (CUE), and intrinsic water-use efficiency (iWUE) showed that drought responses depended on the thermal conditions. Population effects were detected during both drought stress and recovery, while recovery-phase measurements provided additional information on population-specific physiological trajectories. Long-term physiological resilience was not significantly associated with post-stress relative growth rate under either moderate or severe drought, indicating only partial coupling between physiological recovery and the subsequent growth. Partial least-squares analyses further showed that physiological predictors of post-stress growth were context dependent: iWUE had the highest variable importance in projection score in six of nine Temperature × Water-history combinations, but no single predictor consistently dominated across all conditions. Associations with climate origin were trait specific, with recovery-phase iWUE showing a negative relationship with mean annual precipitation at seed origin. Collectively, these findings indicate that drought resilience in white spruce is multidimensional and that recovery provides complementary information on population-level variation that is not fully captured by responses measured during peak stress or by conventional growth metrics.

## 1. Introduction

Climate change is altering the environmental conditions that shape the growth, productivity, and persistence of forest ecosystems worldwide. Rising temperatures, changing precipitation regimes, and increasing atmospheric evaporative demand are expected to intensify drought stress across many regions, with particularly important consequences for temperate and boreal forests (Choat et al., 2012; IPCC, 2023). Projected increases in soil water deficits across northern temperate forests further reinforce concerns regarding future drought exposure and ecosystem vulnerability (Senecal et al., 2026). In boreal ecosystems, warming is occurring at a rate that exceeds the global average, increasing the likelihood of compound heat-drought events and amplifying risks to forest productivity, regeneration, and long-term ecosystem stability (D’Orangeville et al., 2018a,b; Girardin et al., 2016). Recent studies further indicate that forest responses to hotter droughts are increasingly shaped by legacy effects and time-dependent responses, suggesting that the consequences of drought may extend well beyond the disturbance period itself (Serra-Maluquer et al., 2026). Because forest trees are long-lived and migrate slowly relative to the pace of contemporary climate change, some populations may become increasingly maladapted to future environmental conditions (Andalo et al., 2005; Benomar et al., 2022a; Boisvert-Marsh et al., 2022; Davis and Shaw, 2001; Depardieu et al., 2020; Kremer et al., 2012).

These concerns are particularly relevant for boreal conifers, which play fundamental ecological and economic roles across northern forest ecosystems and support major forestry sectors throughout North America. Among these species, white spruce (*Picea glauca* (Moench) Voss) is of particular ecological and economic importance because of its extensive geographic distribution, high commercial value, and widespread use in reforestation and breeding programs. White spruce contributes substantially to timber production and ecosystem functioning across the Canadian boreal forest and is an important species in forest regeneration programs in Canada (Mullin et al., 2011). However, climatic projections suggest that parts of its current range may experience increasingly unsuitable environmental conditions under future warming scenarios, particularly where elevated temperatures interact with reduced water availability or more frequent climatic extremes (Girardin et al., 2016; Lu et al 2019; Sang et al., 2019). Consequently, identifying populations capable of maintaining growth, survival, and adaptive capacity under future climatic conditions has become a major challenge for forest management and conservation. Assisted population migration, based on climate-informed seed transfer models, has been suggested as a proactive climate-adaptation strategy (Aitken and Bemmels, 2016; Andalo et al., 2005; Otis-Prud’homme et al., 2018; Pedlar et al., 2012). Increasing attention to the use of this strategy has also stimulated broader discussion regarding the ecological, operational, and policy implications of deploying forest reproductive material under changing climatic conditions, including in Canada (Benomar et al., 2022b; Klenk and Larson, 2015; Ricard et al., 2021).

Growing evidence indicates that relying solely on growth data, as is common in seed transfer models, is insufficient to develop robust climate-adaptation strategies (Benomar et al., 2022a, b; Depardieu et al., 2020, 2024). There is therefore increasing need to integrate physiological knowledge into these models to better characterize population responses to climatic stress, especially given the increasing frequency and severity of severe climatic episodes (Benomar et al., 2022a; Laverdière et al., 2022; IPCC, 2023). Incorporating such information will help ensure that seed transfer approaches are resilient and effective under a range of future environmental scenarios (Benomar et al., 2022a, b). As such, understanding how populations respond to extreme events such as severe droughts, and the respective roles of local adaptation and phenotypic plasticity in these responses, is an important step toward refining climate-informed seed transfer models (Depardieu et al., 2024).

Local adaptation and phenotypic plasticity represent complementary mechanisms through which tree populations respond to environmental variation. Local adaptation arises when populations evolve genetically differentiated traits in response to historical selection pressures, whereas phenotypic plasticity enables individuals to modify trait expression in response to changing environmental conditions (Nicotra et al., 2010; Savolainen et al., 2007). In long-lived forest trees, both mechanisms are expected to contribute to population resilience under climatic stress. Numerous studies on white spruce have demonstrated population differentiation in growth, phenology, cold hardiness, and responses to environmental stress, while the magnitude and direction of these responses often depend on the trait and environmental context considered ( Analy et al., 2026; Benomar et al., 2016, 2018, 2022a; Casmey et al., 2022; Depardieu et al., 2020, 2024; Sebastian-Azcona et al., 2018; Soro et al., 2023). Provenance tests further indicate that adaptive performance is multidimensional and cannot be fully captured by a single climatic gradient or trait axis (Beaulieu et al., 2004; Li et al., 1997; Otis Prud’homme et al., 2018; Villeneuve et al., 2016).

Recent studies have shown that understanding drought resilience requires moving beyond simple assessments of growth reduction during stress events. Traditionally, drought responses have been evaluated primarily in terms of resistance, defined as the ability to maintain function during a disturbance. However, resilience frameworks increasingly recognize that the capacity to restore physiological function following stress release represents a distinct and equally important component of overall resilience (Depardieu et al., 2020; Gessler et al., 2020; Lloret et al., 2011). Resistance, and recovery may therefore be only partially coupled, and populations that perform similarly during peak stress may differ in their capacity to restore function after stress release. These contrasting components can, in turn, contribute differently to overall resilience, depending on the severity and duration of stress and the environmental conditions during recovery.

Studies across a range of forest ecosystems have demonstrated that resistance and recovery often follow contrasting trajectories and may involve different physiological mechanisms (DeSoto et al., 2020; Gazol et al., 2018, 2025). Furthermore, recent analyses of Canadian forests suggest that recovery dynamics can vary over time and may be shaped by climatic history, previous stress exposure, and species-specific life-history characteristics (Marchand et al., 2025). These findings highlight the importance of stress history and legacy effects in shaping contemporary forest responses to recurrent and intensifying drought events (Serra-Maluquer et al., 2026). Recovery encompasses coordinated processes operating over different timescales, including the restoration of gas exchange and carbon balance, replenishment of carbon reserves, and resumption of structural growth (Gessler et al., 2020). Because these processes may proceed at different rates and involve distinct physiological mechanisms (Depardieu et al., 2024), evaluating recovery trajectories may reveal biologically meaningful variation that is not apparent during periods of maximum stress.

Mechanistically, drought recovery depends on the coordination of carbon acquisition and allocation, and water regulation. Net photosynthesis determines the rate of carbon gain, stomatal conductance regulates both CO₂ uptake and water loss, and respiration represents a major carbon cost associated with maintenance, repair, and metabolic adjustment. These processes are central components of current mechanistic frameworks explaining drought-induced decline and mortality in forest trees (Adams et al., 2017). Consequently, the balance among these processes may strongly influence post-drought performance. Intrinsic water-use efficiency (iWUE), commonly expressed as the ratio of photosynthesis to stomatal conductance, integrates carbon gain relative to stomatal water loss and has been widely used to evaluate plant responses to water limitation (Wang et al., 2026). However, the interpretation of iWUE is often complex because similar values can arise from different physiological strategies (Depardieu et al., 2024), including enhanced photosynthetic capacity or stronger stomatal restriction. Likewise, carbon balance following drought may depend not only on carbon acquisition but also on respiratory demand and allocation priorities associated with tissue maintenance and recovery (Gessler et al., 2020; McDowell et al., 2008). Therefore, evaluating multiple physiological traits simultaneously may provide greater insight into recovery processes than focusing on individual gas-exchange variables in isolation.

Recent work in white spruce further highlighted the complexity of drought adaptation and recovery. Depardieu et al. (2020) demonstrated adaptive genetic variation in drought-related growth resilience among populations, suggesting that drought responses have a heritable component in this species. Similarly, Laverdière et al. (2022) reported significant heritability for drought-response traits and weak genetic correlations with conventional growth traits, suggesting that responses to water limitation may involve partially independent genetic architectures. Additional studies have identified substantial genetic variation among white spruce populations and families in growth, physiological performance, and adaptive traits, supporting the existence of heritable components underlying stress or climatic responses, including the identification of many candidate genes of diverse families and molecular functions (Depardieu et al., 2021; Galeano and Thomas, 2023; Hornoy et al., 2015; Namroud et al., 2008; Ribeyre et al., 2025; Soro et al., 2023). At the molecular level, drought adaptation in white spruce and related conifers has also been linked to variation in several stress-responsive pathways (Van Guelder et al., 2019), including multiple dehydrin genes involved in drought tolerance (Stival Sena et al., 2018).

Despite growing interest in drought resilience, important knowledge gaps remain regarding the mechanisms underlying population responses to drought and subsequent recovery in white spruce. First, relatively few studies have distinguished physiological responses during peak drought stress from those expressed following stress release, making it unclear whether adaptive differentiation is most evident during drought or recovery. Second, although growth performance is commonly used in provenance evaluation, the degree to which physiological recovery is associated with recovery of structural growth remains poorly understood. Populations exhibiting strong restoration of physiological function may not necessarily exhibit the greatest growth recovery, suggesting that different dimensions of drought resilience may be only partially related. Third, while broad climatic gradients such as mean annual temperature and precipitation are frequently used to guide seed transfer and assisted migration decisions, it remains uncertain whether these climatic descriptors adequately predict population variation in drought resistance, recovery and resilience.

Given these uncertainties, the objectives of this study were to: (i) quantify the physiological responses of white spruce populations to drought and temperature treatments during the stress phase; (ii) evaluate population variation in short- and long-term post-drought recovery; (iii) determine whether physiological recovery is associated with recovery of structural growth; and (iv) assess whether drought resistance, recovery and resilience traits are associated with climatic conditions at seed source origins. We hypothesized that severe drought would impose a strong physiological constraint across populations, thereby reducing the expression of population differentiation during drought. We further hypothesized that population differentiation would become more evident during recovery than during the stress phase, consistent with recovery representing a distinct component of drought resilience. We also expected recovery-related physiological traits to be positively associated with post-stress growth performance. Finally, we hypothesized that, if drought resilience reflected broad climatic adaptation, then resistance, recovery, and resilience-related traits should be associated with climatic conditions at seed origins.

## 2. Material and methods

### 2.1. Plant material

The study used ten genetically distinct white spruce (*Picea glauca*) seed sources originating from different regions of Canada: two natural seed sources from southern Ontario, three natural seed sources from Alberta, and five seed-orchard seed sources from Quebec from mass selection in natural stands based on overall healthy phenotypic conditions. These seed sources were selected to represent a broad portion of the natural distribution white spruce, extending from the southern to the northern limits of the species and covering a latitudinal gradient from 43.77°N to 58.62°N (Table 1, Figure 1). Climatic variables associated with the seed origins, including latitude, longitude, elevation, mean annual temperature (MAT), and mean annual precipitation (MAP), were compiled for the 1991–2020 period and were subsequently used in climate-of-origin analyses. Provincial nurseries provided one-year-old seedlings (1+0) of the different seed sources, which were subsequently grown under common environmental conditions at a private forest nursery for one additional year beginning in spring 2021. These seedlings therefore served as the starting material for producing the two-year-old (2+0) seedlings used in the experiment. The 2+0 seedlings were available for experimental use in spring 2022. Growing the seedlings under common nursery conditions for an additional year was intended to reduce pre-experimental environmental variation among seed sources, although residual effects of earlier nursery production conditions cannot be entirely excluded.

**Figure 1.**
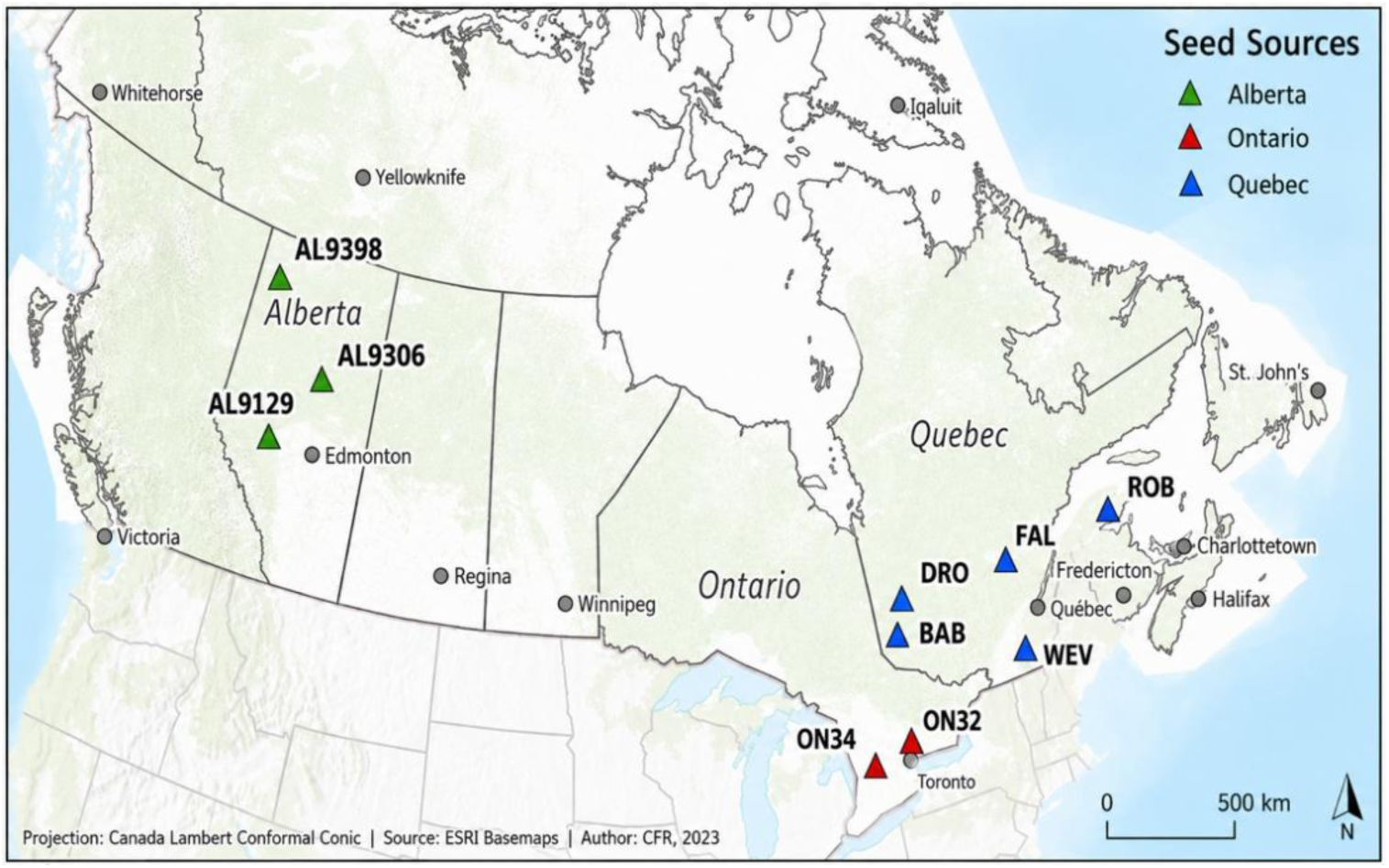
Geographic distribution of the ten white spruce seed sources included in the study. Seed sources originated from Alberta (AL9129, AL9306, AL9398), Ontario (ON32, ON34), and Quebec (WEV, BAB, DRO, ROB, FAL).

**Table 1.**
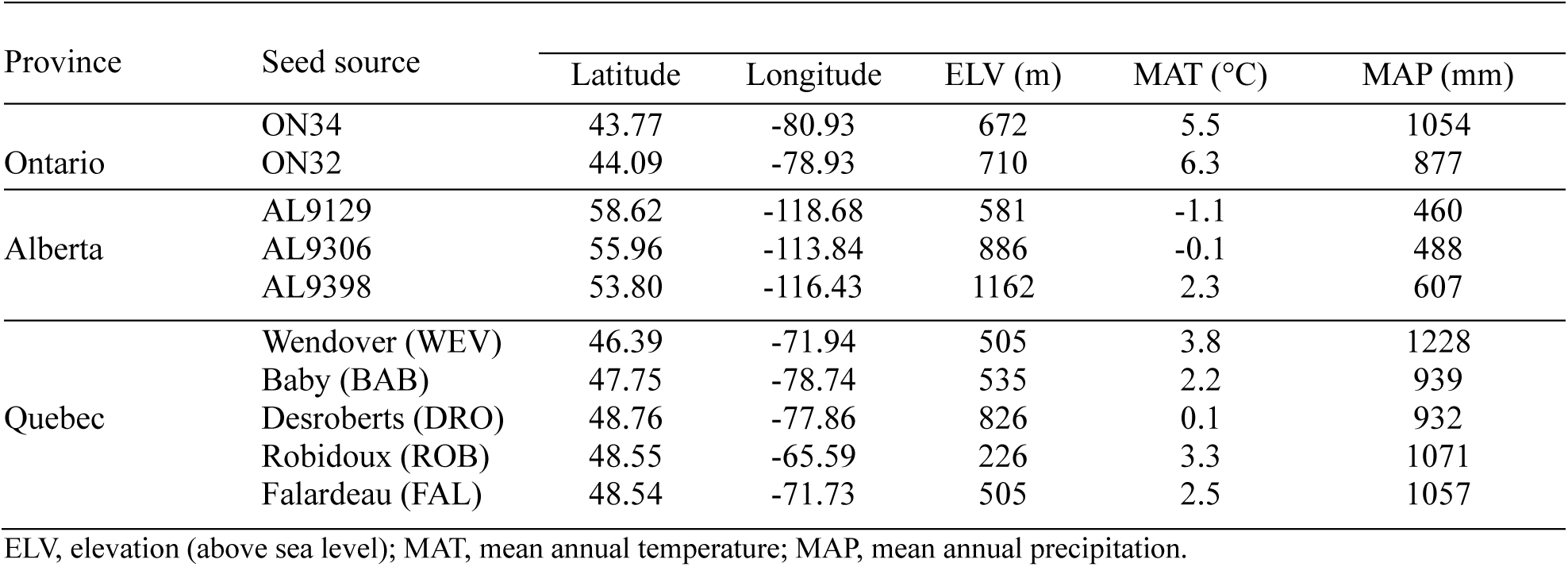
Geographic origin and climatic characteristics of the ten white spruce seed sources used in the experiment. Climatic variables represent 1991–2020 climate normals for each seed-source location.

### 2.2. Experimental design

The experiment was carried out in greenhouses at Université Laval (Quebec, Canada) from May 2022 to September 2023. Seedlings were transplanted into 4-L pots containing a standard nursery substrate composed of peat, vermiculite, and perlite (3/1/0.5 v v^−1^). The volumetric water content of the substrate was maintained at 0.45-0.50 cm^3^ cm^−3^ during the first 3-4 weeks of the experiment, until treatment initiation. During the growing season, seedlings were fertilized once per week using standard mineral formulations containing mainly nitrogen (N), phosphorus (P), and potassium (K), following the fertilization protocol used at Université Laval. The fertilizing solution was applied to each 4-L pot using a precision automatic micropipette. The cumulative amounts supplied per plant per growing season were 48.9 mg NO₃⁻, 17.8 mg P, and 36.3 mg K.

Seedlings were subjected to three temperature treatments (Warm, Mild, and Cold) and three water regimes using a split-split plot experimental design. Temperature treatments were applied at the greenhouse-compartment level, with one greenhouse compartment assigned to each temperature regime. Each compartment was subdivided into four blocks, and each block was further divided into three plots corresponding to the three water regimes. Within each plot, the ten seed sources were randomly distributed, with three seedlings per seed source. Consequently, each temperature treatment included 360 seedlings (4 blocks × 3 water regimes × 10 seed sources × 3 seedlings), resulting in a total of 1,080 seedlings across the three temperature treatments.

The three temperature treatments were designed to represent contrasting thermal conditions associated with the southern, central, and northern portions of the natural geographic distribution of white spruce, respectively, while also allowing us to assess the potential responses of different seed sources to future climate conditions. The Mild and Cold regimes were based on observed regional mean temperature during the 2011-2021 period in Quebec City and Ford McMerry, respectively. These locations represent contrasting climatic conditions, with Quebec City reflecting conditions within the central part of the species’ distribution and Fort McMurray representing its northern distributional limit.

The Warm regime was based on projected mid-century climatic conditions for Quebec City in 2051, derived from CMIP5 climate simulations. Its selection was informed by a comparison between the current growing-season climate at Owen Sound, Ontario, representing the southern limit of white spruce distribution, and the projected 2051 climate for Quebec City. This comparison indicated that the projected climate for Quebec City would be approximately 0.6 °C warmer than the current climate at Owen Sound. Because one of the objectives of the experiment was to evaluate the potential responses of Quebec seed sources to climate change, we selected the projected 2051 climate for Quebec City as the Warm treatment rather than using the current climate at the southern distributional limit.

For each temperature regime, daytime maximum and nighttime minimum temperatures were maintained at predetermined target values and adjusted monthly to reflect seasonal changes in growing conditions (Supplementary Figure S1). The climatic data and specific temperature values used to establish the three regimes are provided in Supplementary Table S1. Photoperiod was kept constant throughout the experiment. Within each temperature treatment, three treatments of varying drought stress were applied: (i) a well-watered control, in which substrate volumetric water content was maintained at 0.40-0.45 cm^3^ cm^-3^; (ii) moderate drought, maintained at 0.15-0.20 cm^3^ cm^-3^; and (iii) severe drought, maintained at 0.10 cm^3^ cm^-3^. Water treatments were imposed from 12 May to 28 June 2022. Substrate water content was monitored twice a week using a FieldScout TDR 350 soil moisture meter and adjusted manually if needed. Drought treatments were defined by target substrate water contents rather than fixed irrigation volumes, allowing water inputs to be adjusted according to substrate drying and thereby maintaining more comparable moisture conditions across experimental units. To minimize within-greenhouse environmental heterogeneity, pots were rotated regularly within blocks, while environmental conditions were continuously monitored throughout the experiment. The experimental timeline was organized into three biologically distinct phases. The first phase corresponded to the drought-stress period in summer 2022, during which the three water regimes were imposed. The second phase represented short-term recovery in September 2022, following rewatering while maintaining the respective thermal treatments. The third phase corresponded to long-term recovery during the subsequent growing season in 2023, when seedlings were returned to the greenhouses under similar thermal conditions and maintained under well-watered conditions (0.45-0.50 cm^3^ cm^-3^).

### 2.3. Gas exchange measurements

Gas exchange measurements were carried out during the three experimental phases: the 2022 stress phase, short-term recovery phase following rewatering in 2022, and the long-term recovery phase during the subsequent growing season in 2023. Light-saturated photosynthesis (*A*_n_) and dark respiration (*R*_d_) were measured using a portable photosynthesis system LI-6800 (LI-COR Biosciences, Lincoln, NE, USA) equipped with lighted 6800-13 Large Leaf and Needle Chamber during the stress phase and LI-6400 (LI-COR Biosciences, Lincoln, NE, USA) equipped with a lighted Opaque Conifer Chamber (6400-22L, Li-Cor, Lincoln, NE, USA) during both the short-term and long-term recovery phases.

Measurements were performed on one randomly selected seedling per seed source, block, water regime, and temperature treatment, resulting in 360 seedlings per measurement phase (1 seedling x 10 seed sources x 4 blocks x 3 water regimes x 3 growth temperatures). Measurements of *A*_n_ and *R*_d_ were conducted on current-year needles that had developed under the imposed growth temperature and water regime treatments.

During measurements, the CO₂ concentration inside the cuvette was maintained at approximately 400 µmol mol^-1^, relative humidity at 65-75%, leaf temperature at 25 °C, and vapor pressure deficit (VPD) at 1.2-1.5 kPa. Air flow was maintained at 300 µmol s^-1^, and photosynthesis was measured under a saturating photosynthetic photon flux density (PPFD) of 1000 µmol m^-2^ s^-1^. *R*_d_ was measured after 10-15 min in darkness inside the cuvette by turning off the LED light source following the *A*_n_ measurement. Needles were separated from the shoot, and their projected leaf area was determined using WinSEEDLE software (Regent Instruments Inc., Quebec, Canada). The projected leaf area was then used to adjust the gas exchange values to reflect actual leaf area. Intrinsic water use efficiency (iWUE) was calculated as the ratio of *A*_n_ to stomatal conductance (*g*_s_) i.e., iWUE =*A*_n_/*g*_s_.

### 2.4. Measurement of seedling height and terminal shoot length

Total seedling height and terminal shoot length were measured at the end of the 2022 and 2023 growing season using a millimeter ruler. The measurements obtained at the end of the 2022 growing season provided a measure of seedling size following the drought treatment, whereas those obtained at the end of the 2023 growing season represented structural growth following an additional growing season under well-watered conditions.

Because absolute final seedling size may be influenced by pre-existing differences in initial size, post-drought growth performance was evaluated primarily using relative growth rate (RGR) estimated from the difference between the natural logarithms of total seedling height measured at the end of the 2022 and 2023 growing seasons, over an approximately one-year interval.

### 2.5. Statistical analyses

Statistical analyses were conducted to evaluate physiological responses during drought, short- and long-term recovery following rewatering, and the persistence of drought effects during the subsequent growing season. All analyses were conducted in R (R Core Team, 2025) using linear mixed-effects models where appropriate, with model structures reflecting the hierarchical organization of the split-split plot experimental design. Temperature regime, water regime, seed source, and their interactions were treated as fixed effects, whereas block nested within temperature was included as a random effect for analyses conducted within the greenhouse experiment. Because repeated measurements on the same seedlings were not consistently feasible across all experimental phases, physiological and growth variables were analyzed using a population-level sampling framework.

#### 2.5.1. Analysis of treatment effects during the stress phase

During the stress phase, core physiological variables, including net photosynthesis (*A_n_*), stomatal conductance (*g_s_*), dark respiration (*R_d_*), intrinsic water-use efficiency (iWUE), and carbon use efficiency (CUE), were analyzed as a function of temperature regime, water regime, population, and their interactions. Block nested within temperature regime was included as a random effect. The general model structure was:

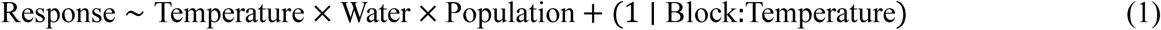

This analysis provided the statistical basis for testing the non-additive effects of temperature and drought and for determining whether population differentiation was expressed during the stress phase.

#### 2.5.2. Analysis of treatment effects during recovery phases

For recovery analyses, physiological responses were evaluated within a phase-based framework distinguishing short-term recovery (Recovery_2022) from long-term recovery (Recovery_2023). Recovery-phase models included temperature, population, phase, and their interactions as fixed effects. The general model structure was:

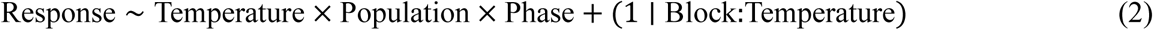

This modelling strategy was used for the primary response variables and for integrative physiological indices when comparisons between the two recovery phases were required. Because all seedlings were maintained under a common well-watered regime during the recovery phases, water regime was not included as a fixed effect when comparing Recovery_2022 and Recovery_2023 directly. However, the influence of previous drought exposure (legacy effects) was evaluated separately using recovery, resilience, and Δ-based metrics in which drought history remained explicitly represented.

#### 2.5.3. Carbon and water use indices

A leaf-level carbon balance index, hereafter referred to as carbon use efficiency (CUE), was calculated as the ratio of leaf respiration to net photosynthesis (CUE = *R_d_*/*A_n_*). Although this metric does not represent ecosystem-level carbon use efficiency in the classical sense, it provides a physiologically meaningful proxy of respiratory carbon cost relative to carbon assimilation and was therefore used to evaluate post-stress carbon balance and potential legacy effects.

These indices were analyzed in the same modelling framework as the core physiological variables because they represent central interpretive traits in the study. In particular, iWUE was used to assess how seedlings balanced carbon assimilation and water loss under stress and recovery, whereas CUE was used to evaluate the degree to which post-stress carbon economy remained constrained by respiratory demand.

#### 2.5.4. Resistance, recovery, and resilience indices

Resistance, recovery capacity, and resilience were calculated at the population-treatment level following the conceptual framework of Lloret et al. (2011) to characterize physiological responses during and after drought. Resistance (*R_t_*) was calculated as the ratio of net photosynthesis under stress to that of the corresponding contemporaneous well-watered control:

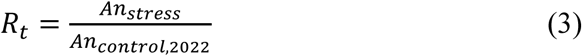

Recovery capacity (*R_c_*) was calculated as the ratio of net photosynthesis measured during short-term recovery in 2022 to that measured during the preceding stress phase:

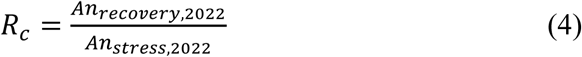

Long-term resilience (*R_s_*) was calculated as the ratio of net photosynthesis during recovery in 2023 to that of the corresponding contemporary well-watered control:

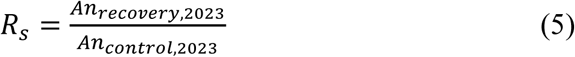

These indices were calculated separately for moderate and severe drought treatments. For each drought severity, indices were analyzed using models including temperature, populations, and their interactions as fixed effects.

To complement these ratio-based indices, Δ-based recovery metrics were calculated to quantify the magnitude and direction of physiological change within population × treatment trajectories while minimizing interpretive bias associated with direct comparisons of absolute measurement obtained using different gas-exchange systems. Short and long-term changes were calculated relative to the 2022 stress phase as:

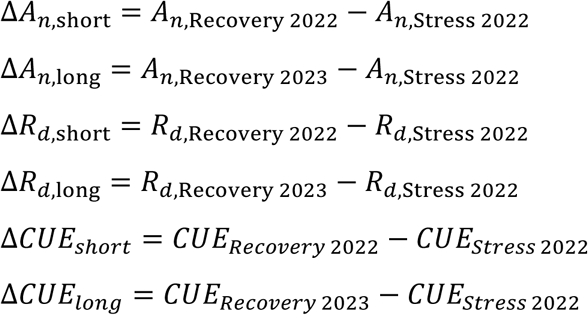

These Δ-based variables were used to characterize directional physiological change relative to the stress phase rather than absolute differences among measurement system or years.

#### 2.5.5. Climate-of-origin analyses

The relationships between geographic and climatic characteristics, including latitude, longitude, MAT, and MAP of seed sources and long-term recovery traits, including relative growth rate, iWUE, CUE, and resilience metrics, were assessed using linear or quadratic regression models. These analyses aimed to determine whether the observed patterns were consistent with clinal variation without treating such associations as direct evidence of local adaptation. For long-term recovery iWUE following severe drought, only recorded valid values were used without reconstructing or imputing missing observations. Population means were first calculated within each thermal regime and then averaged with equal weighting across the three regimes for overall climate-of-origin analyses. Linear regression models were used to assess relationships between each trait and climatic origin within each thermal regime, and alternative quadratic models were also evaluated to determine whether non-linear clinal patterns improved model fit. Robust regression and influence diagnostics were also examined as sensitivity analyses, and the Benjamini–Hochberg procedure was applied to the nine MAT–trait comparisons. These analyses were treated as targeted secondary analyses rather than as the primary inferential framework of the study.

#### 2.5.6. Growth–physiology relationships analyses

To determine whether post-stress physiological performance was associated with subsequent growth, relative growth rate in 2023 was analyzed in relation to physiological traits measured during the stress and recovery phases. Because RGR standardizes growth relative to initial seedling size, it was used as the primary growth response variable to minimize bias associated with initial height differences. Regression analyses were used to evaluate relationship between post-stress growth and recovery-related physiological traits (*R_c_*, *R_s_*, Δ-based metrics, CUE, and iWUE), and to assess whether physiological recovery was associated with post-drought growth performance.

#### 2.5.7. Mechanistic and multivariate analyses

Additional physiological variables were examined to support the mechanistic interpretation of treatment responses. Intercellular CO_2_ concentration (*C*_i_), the *C*_i_/*C*_a_ ratio, and chamber vapour pressure deficit (VPD) were used as mechanistic explanatory variables to support the interpretation of stomatal and non-stomatal limitations to photosynthesis.

Principal component analysis (PCA) was used to examine multivariate relationship among resistance, recovery capacity, long-term resilience, post-stress RGR, and CUE. Separate PCAs were conducted for moderate and severe drought using matched observation. Resilience indices were log-transformed, and all variables were standardized before analysis.

#### 2.5.8. Assumption checking and post-hoc comparisons

For all models, residual distributions were examined to assess normality and homoscedasticity. When required, variables were transformed prior to analysis to improve model fit and satisfy model assumptions. Post-hoc comparisons among treatment combinations were performed using Tukey-adjusted contrasts where appropriate, and statistical significance was evaluated at *α* < 0.05.

#### 2.5.9 Partial Least Squares regression

Partial Least Squares (PLS) regression was used to identify recovery-phase physiological traits associated with post-drought growth performance. Physiological variables measured during the Recovery_2023 phase (net photosynthesis, stomatal conductance, and intrinsic water-use efficiency (iWUE = *A_n_*/*g_s_*) were used as predictor, and post-drought RGR was used as the response variable. Separate PLS models were fitted for each Temperature × Drought-history combination. Variable Importance in Projection (VIP) scores were used to assess the relative contribution of each predictor with VIP >1.0 considered indicative of influential predictors.

Model assumptions were assessed using residual and Q-Q plots, together with convergence and singularity diagnostics; sensitivity analyses using transformed responses were also conducted where departures from model assumptions were evident.

## 3. Results

### 3.1 Physiological collapse under severe drought stress

Severe drought resulted in a strong physiological constraint detectable across all white spruce populations analyzed. During the 2022 stress phase, water regime significantly affected *A_n_*, *g_s_*, *R_d_*, CUE, and iWUE (Figure 2; Table 2). Importantly, significant Temperature × Water regime interactions were detected for *A_n_*, *g_s_*, CUE, and iWUE, indicating that the magnitude of drought effects depended on the thermal environment. Pairwise comparisons showed significant reduction in *A*ₙ and *g*ₛ from well-watered to moderate drought across all thermal regimes, with further reductions from moderate to severe drought in the Mild and Cold regimes. Although population effects were detected for *A_n_*, *g_s_*, and *R_d_*, no significant pairwise difference in *A_n_* and *g_s_* were detected among populations under either moderate or severe drought.

**Figure 2.**
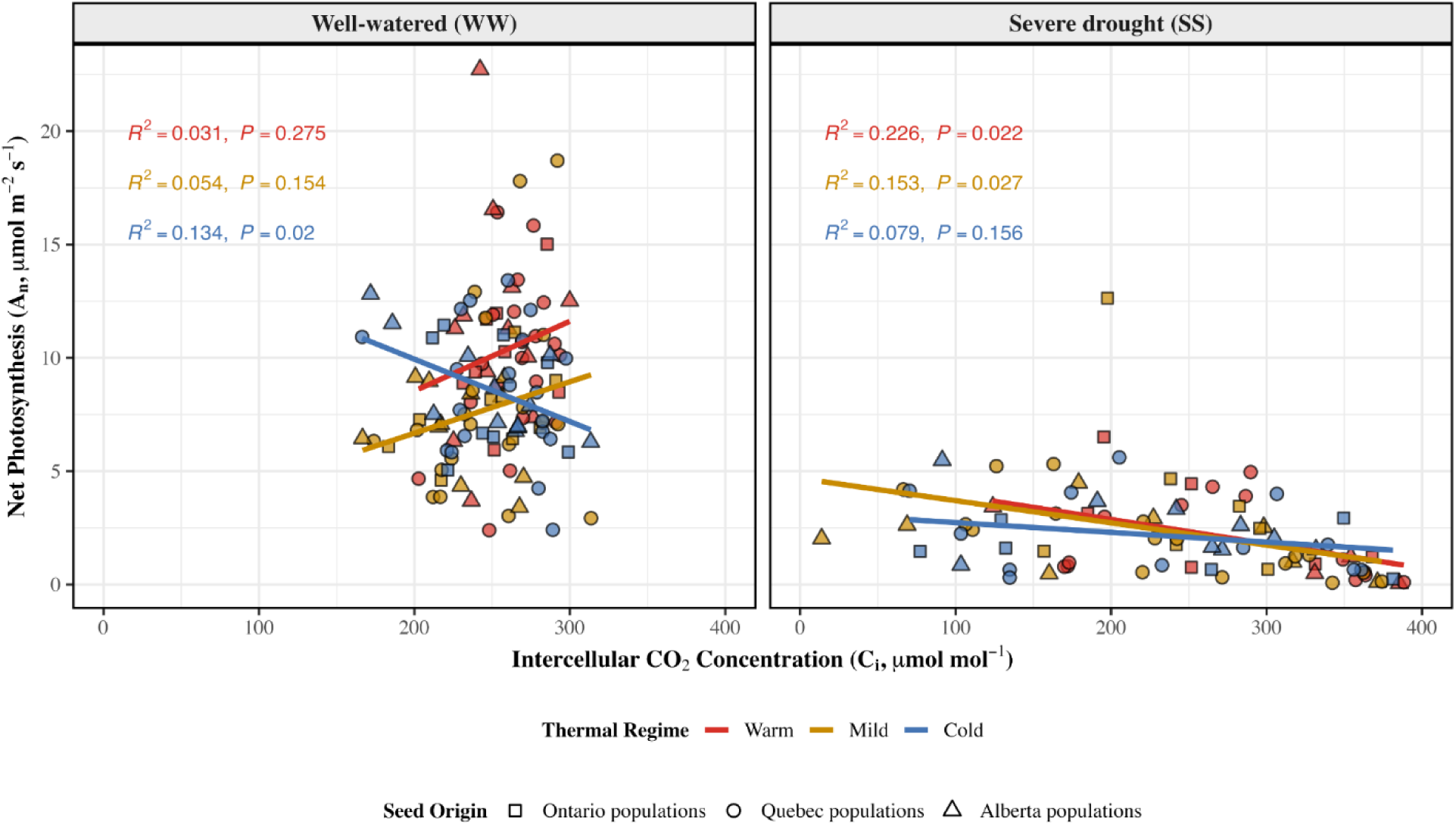
Relationship between net photosynthesis (*A_n_*) and intercellular CO₂ concentration (*C_i_*) under well-watered (WW) and severe drought (SS) conditions. Data from ten white spruce populations were pooled within each thermal regime (Warm, Mild and Cold). Solid lines represent linear regressions fitted separately for each thermal regime. Under severe drought, significant negative relationships between *A_n_* and *C_i_* were observed in the Warm and Mild regimes, whereas no significant relationship was detected in the Cold regime. Each point represents an individual seedling measurement. Sample sizes for WW/SS were 24/19 for Ontario, 60/42 for Quebec, and 35/21 for Alberta; differences in sample sizes reflect missing gas-exchange measurements.

**Table 2.** Type III ANOVA results from linear mixed-effects models evaluating physiological responses during the 2022 stress phase and across the short and long-term recovery phases (2022-2023). Models included block nested within thermal regime as a random effect.

| **Effect** | ***A*<sub>n</sub>** |  | ***g*<sub>s</sub>** |  | ***R<sub>d</sub>*** |  | **CUE** |  | **iWUE** |  |
|  | **F-value** | ***P*** | **F-value** | ***P*** | **F-value** | ***P*** | **F-value** | ***P*** | **F-value** | ***P*** |
|---|---|---|---|---|---|---|---|---|---|---|
| **Stress phase (2022)** |  |  |  |  |  |  |  |  |  |  |
| Temperature (T) | 0.28 | 0.760 | 1.40 | 0.291 | 5.34 | **0.028** | 2.18 | 0.165 | 2.41 | 0.137 |
| Population (Pop) | 2.01 | **0.039** | 2.60 | **0.007** | 2.33 | **0.016** | 1.69 | 0.093 | 1.25 | 0.264 |
| Water regime (W) | 165.60 | **<0.001** | 155.55 | **<0.001** | 78.86 | **<0.001** | 30.63 | **<0.001** | 6.17 | **0.002** |
| T × Pop | 0.97 | 0.500 | 0.83 | 0.659 | 0.82 | 0.674 | 0.77 | 0.737 | 0.63 | 0.877 |
| T × W | 7.21 | **<0.001** | 12.47 | **<0.001** | 2.24 | 0.066 | 2.97 | **0.020** | 3.37 | **0.011** |
| Pop × W | 1.67 | **0.046** | 1.85 | **0.021** | 1.33 | 0.167 | 1.63 | 0.055 | 0.92 | 0.557 |
| T × Pop × W | 1.37 | 0.090 | 1.11 | 0.322 | 1.16 | 0.254 | 0.76 | 0.826 | 0.68 | 0.914 |
| **Recovery phases (2022–2023)** |  |  |  |  |  |  |  |  |  |  |
| Temperature (T) | 1.96 | 0.199 | 0.98 | 0.415 | 0.72 | 0.514 | 2.03 | 0.186 | 2.23 | 0.167 |
| Population (Pop) | 3.83 | **<0.001** | 3.26 | **<0.001** | 0.26 | 0.985 | 1.67 | 0.093 | 2.41 | **0.011** |
| Phase | 18.49 | **<0.001** | 1.82 | 0.177 | 0.97 | 0.325 | 0.57 | 0.450 | 3.83 | 0.051 |
| T × Pop | 1.82 | **0.021** | 0.79 | 0.711 | 1.26 | 0.207 | 1.12 | 0.324 | 1.00 | 0.461 |
| T × Phase | 1.56 | 0.211 | 13.48 | **<0.001** | 3.61 | **0.028** | 1.28 | 0.279 | 19.59 | **<0.001** |
| Pop × Phase | 0.74 | 0.671 | 0.54 | 0.842 | 1.22 | 0.280 | 1.23 | 0.271 | 1.34 | 0.214 |
| T × Pop × Phase | 0.79 | 0.709 | 1.16 | 0.286 | 1.12 | 0.332 | 0.71 | 0.806 | 0.85 | 0.638 |

Notes. *A<sub>n</sub>*, net photosynthesis; *g*<sub>s</sub>, stomatal conductance; *R*<sub>d</sub>, leaf dark respiration; CUE, carbon use efficiency; and iWUE, intrinsic water-use efficiency. Models included block nested within thermal regime as a random effect. Significant effects are shown in bold (*P* < 0.05). The relationship between *A<sub>n</sub>* and intercellular CO<sub>2</sub> concentration (*C<sub>i</sub>*) changed markedly under severe drought conditions (Figure 2). Under well-watered conditions, photosynthetic rates were broadly distributed across the observed range of *Ci* values, with no consistent relationship across thermal regimes. In contrast, severe drought was associated with elevated *C<sub>i</sub>* values and very low *A<sub>n</sub>*. Significant negative relationships (at *P* < 0.05) were detected between *A<sub>n</sub>* and *C<sub>i</sub>* under the Mild (*P* = 0.027) and Warm (*P* = 0.022) thermal regimes, whereas the relationship was not significant under the Cold regime (*P* = 0.16).

Water regime strongly affected all physiological traits during the stress phase (Table 2). Significant Temperature × Water regime interactions were detected for *A_n_*, *g_s_*, CUE, and iWUE. Pairwise comparisons showed significant reductions in *A_n_* and *g_s_* from well-watered to moderate drought across all thermal regimes, with further reductions from moderate to severe drought in the Mild and Cold regimes. Although population effects were detected for *A_n_*, *g_s_*, and *R_d_*, no significant pairwise differences in *A_n_* or *g_s_* were detected among populations under either moderate or severe drought.

### 3.2 Recovery reveals contrasting physiological trajectories among populations

During recovery, population effects persisted for *A_n_*, *g_s_*, and iWUE, while the recovery phase significantly affected *A_n_* and interacted with temperature for *g_s_*, *R_d_*, and iWUE (Table 2). Following rewatering, gas-exchange traits generally recovered, although the magnitude and subsequent trajectories of recovery varied among populations (Figure 3). Most populations showed substantial increases in *g_s_* and *A_n_* during short-term recovery. During long-term recovery, trajectories diverged, with some populations maintaining or further increasing *g_s_* and *A_n_*, whereas others showed lower values than during short-term recovery. Dark respiration also recovered following drought, but its subsequent trajectory varied among populations. Population-specific short- and long-term recovery patterns across the three thermal regimes are shown in Supplementary Figure S4.

**Figure 3.**
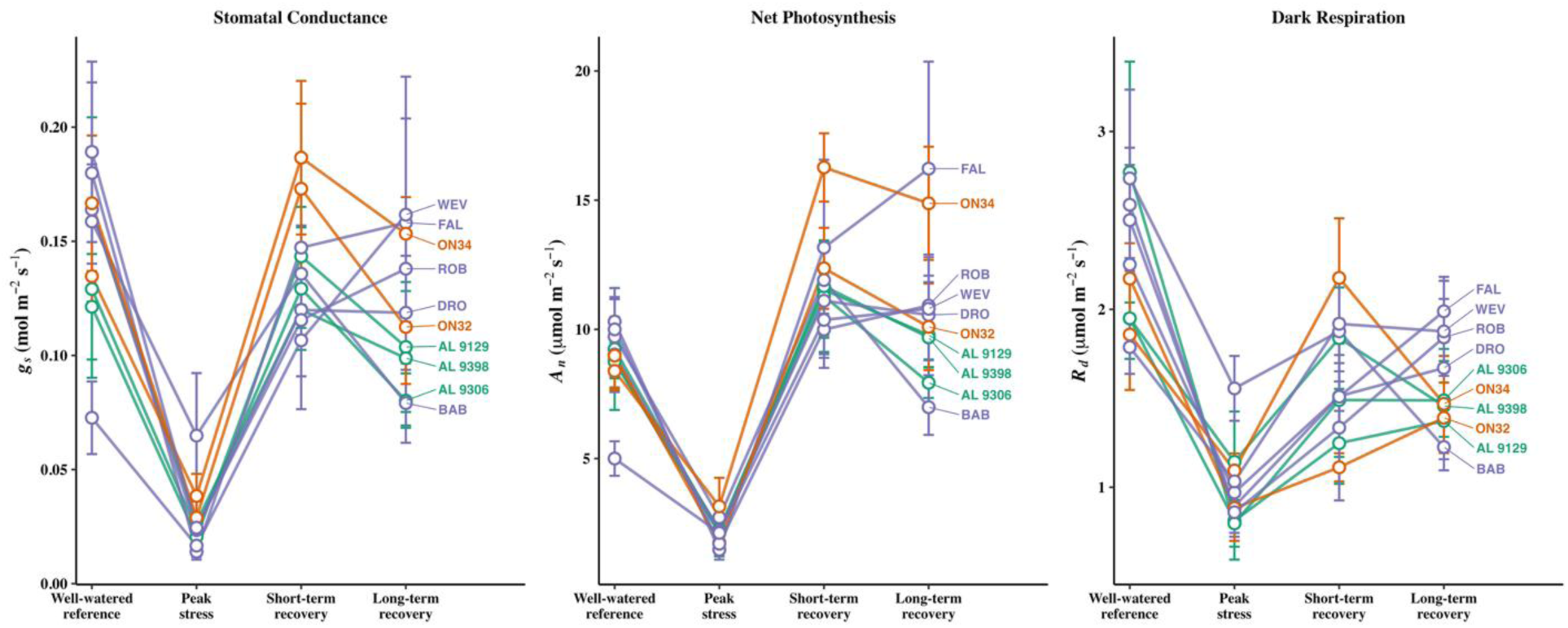
Population-level physiological trajectories following severe drought stress. Panels show stomatal conductance (*g_s_*), net photosynthesis (*A_n_*), and dark respiration (*R*_d_) across the contemporary well-watered reference, severe drought (2022), short-term recovery following rewatering (2022), and long-term recovery during the subsequent growing season (2023). The well-watered reference represents contemporary well-watered seedlings measured during the 2022 stress phase. Dark respiration is presented as a positive respiration magnitude. For each population and experimental phase, observations were first averaged within each thermal regime, and the resulting thermal-regime means were then averaged with equal weighting across the available thermal regimes. Error bars represent the standard error of the mean (SEM) among thermal regime means.

Drought-response indices revealed distinct patterns under moderate and severe drought stress (Table 3; Figure 4). Under moderate drought, resistance (*R*_t_) differed significantly among thermal regimes (*P* < 0.001) and populations (*P* = 0.019), whereas the Temperature × Population interaction was not significant (*P* = 0.407). Post-hoc comparison showed lower resistance under the Warm regime than under the Mild (*P* < 0.001) and Cold (*P* < 0.018) regimes, whereas the Mild and Cold regime did not differ significantly. Population differences in resistance under moderate drought were comparatively limited, with WEV exhibiting higher *R*_t_ than AL9306 (*P* = 0.007) and ROB (*P* = 0.030) after Tukey tests. Neither recovery capacity (*R*_c_) nor resilience (*R*_s_) showed significant effects of temperature, population, or their interaction under moderate drought (*P* > 0.05).

**Figure 4.**
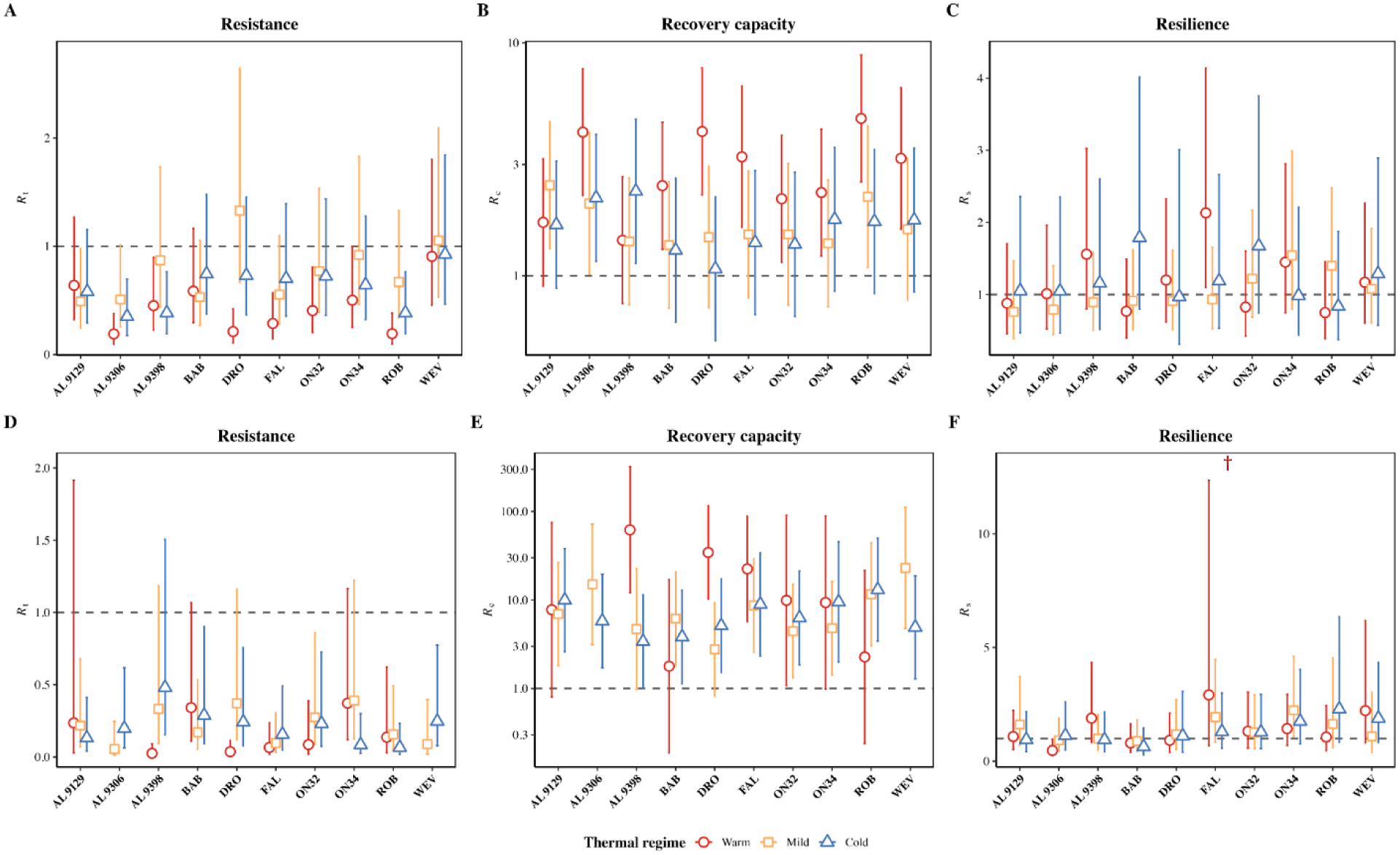
Model-based estimates of resistance (*R_t_*), recovery capacity (*R_c_*), and resilience (*R_s_*) across white spruce populations and thermal regimes under moderate (A-C) and severe (D-F) drought stress. Points represent estimated marginal means, and error bars indicate 95% confidence intervals from the final linear mixed-effects models. Thermal regimes are shown as Warm, Mild, and Cold. The horizontal dashed line at 1 represents equivalence with the corresponding reference condition. Recovery capacity (*R_c_*; B, E) is displayed on a logarithmic scale. Non-estimable treatment combinations resulting from unavailable index values are not shown. The dagger (†) in panel F identifies FAL under the Warm regime and severe drought, for which only one valid observation was available (n=1). Consequently, this model-based estimate is associated with substantial uncertainty and should be interpreted with caution.

**Table 3.**
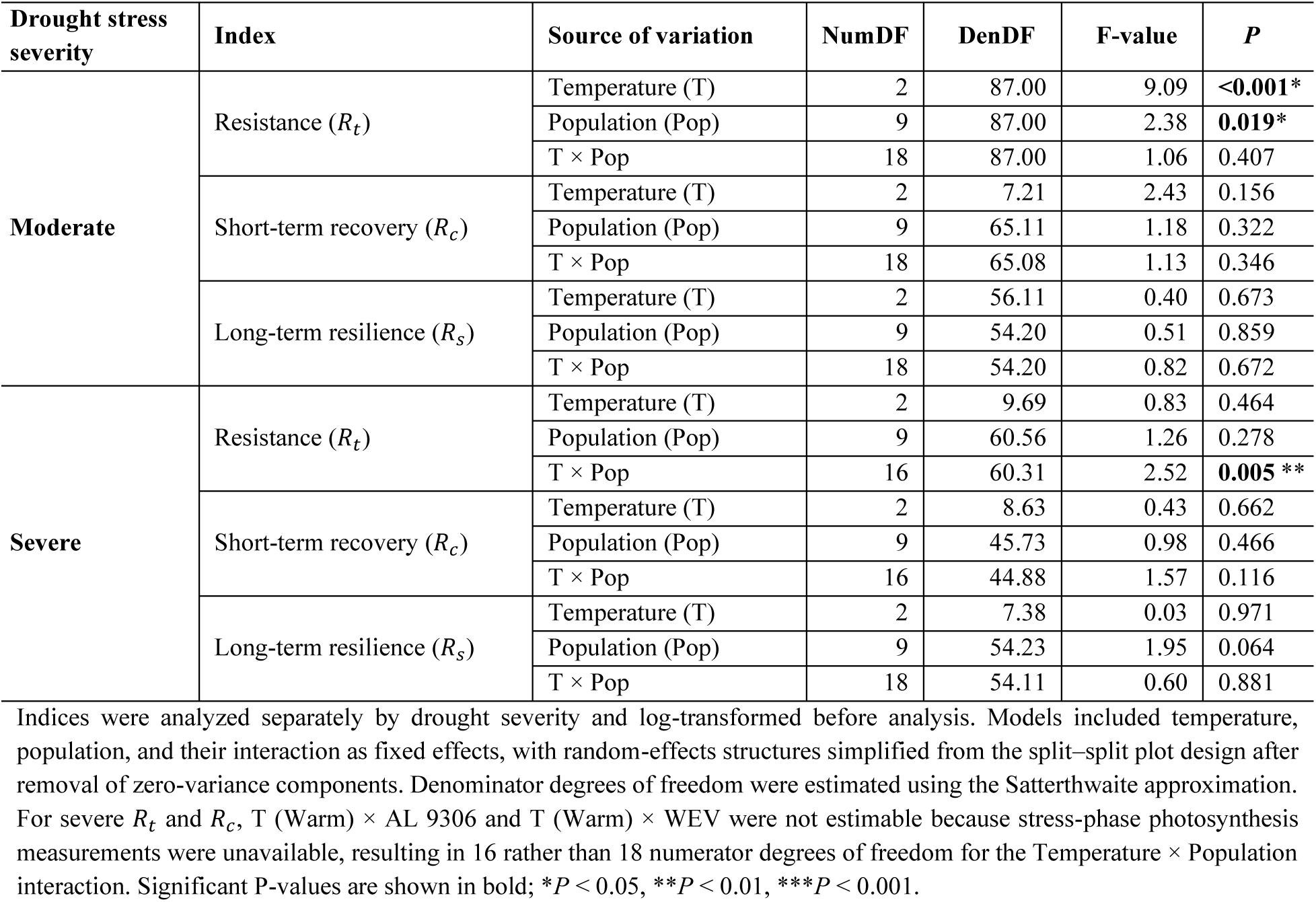
Linear mixed-effects model ANOVA for physiological resistance (*R_t_*), recovery capacity (*R*_c_), and resilience (*R*_s_) under moderate and severe drought.

Under severe drought stress, resistance showed a significant Temperature × Population interaction (*P* = 0.005), whereas the main effects of Temperature (*P* = 0.464) and Population (*P* = 0.278) were not significant. This interaction indicated that population differences in resistance depended on thermal regime under severe drought (Figure 4D). In contrast, neither recovery capacity nor resilience showed a significant Temperature × Population interaction (*R*_c_: *P* = 0.116; *Rs*: *P* = 0.881), and their main effects were also non-significant (*P* > 0.05). However, population variation in resilience under severe drought approached, but did not reach, statistical significance (*P* = 0.064).

### 3.3 Physiological resilience is decoupled from structural growth

To determine whether stronger physiological recovery was associated with enhanced structural performance, we examined the relationship between long-term physiological resilience (*R_s_*) and post-stress relative growth rate (RGR) across populations and thermal regimes separately under moderate and severe drought stress (Figure 5). Long-term physiological resilience was not significantly associated with RGR under either drought stress intensity after accounting for thermal regime, population, and the experimental blocking structure (moderate drought, *P* = 0.967; severe drought, *P* = 0.966). Thus, variation in long-term physiological recovery was not consistently associated with variation in post-stress structural growth.

**Figure 5.**
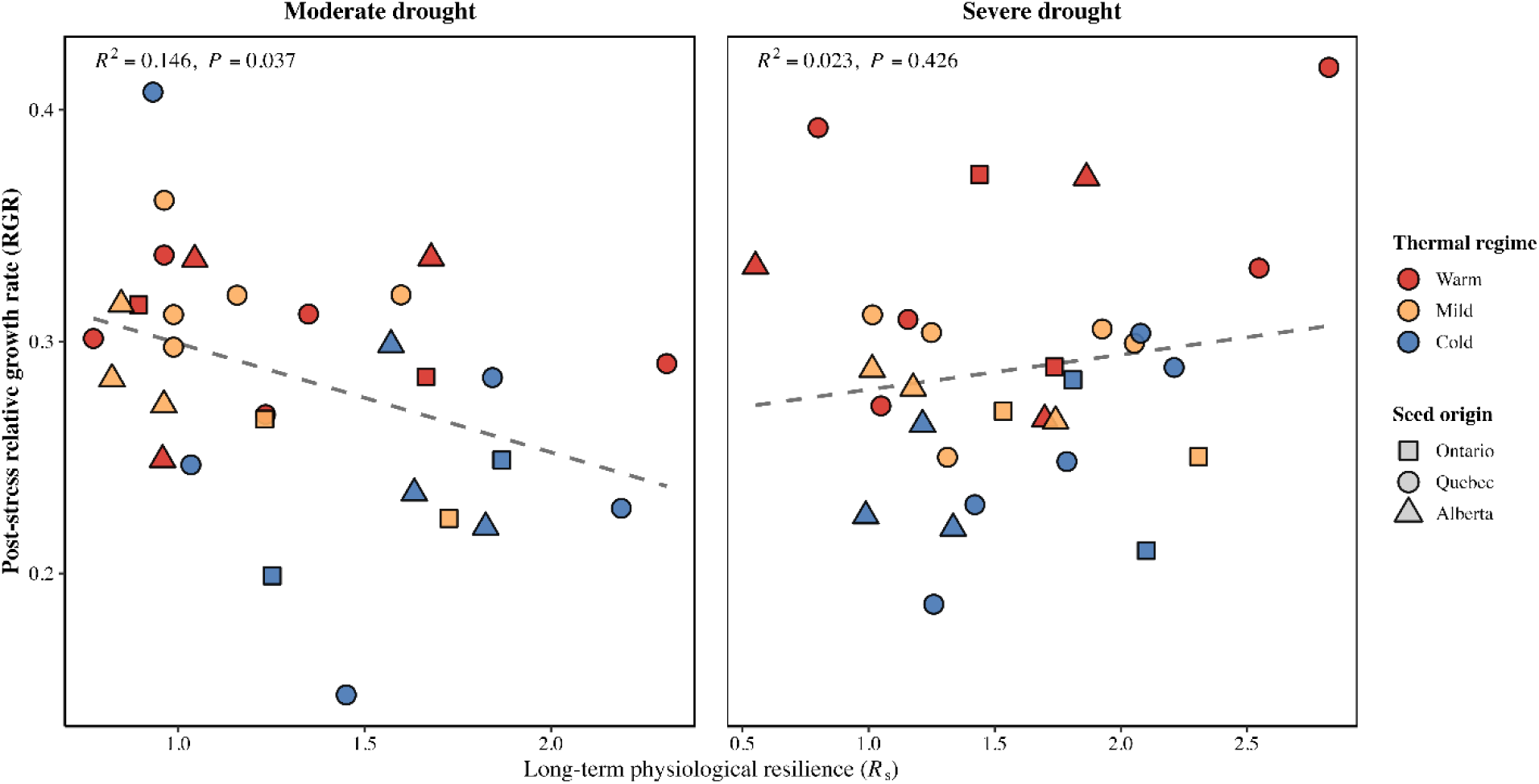
Relationships between long-term physiological resilience (*R_s_*) and post-stress relative growth rate (RGR, year^-1^) in white spruce under moderate and severe drought stress. Each point represents a Population × Thermal regime combinations. Colors indicate thermal regime (Warm, Mild, and Cold), and symbols indicate seed origin (Ontario, Quebec, and Alberta). Dashed grey lines represent descriptive linear fits.

This lack of association was evident under both drought intensities, despite substantial variation in *R_s_* and RGR among Population × Thermal regime combinations (Figure 5). The descriptive trends differed between moderate and severe drought stress, but neither provided evidence that greater long-term physiological resilience was associated with greater post-stress structural growth.

Principal component analysis showed that multivariate relationships among resilience indices, growth, and carbon use efficiency differed between drought stress intensities (Figure 6). Under moderate drought, PC1 and PC2 explained 37.3% and 25.9% of the total variation, respectively.

**Figure 6.**
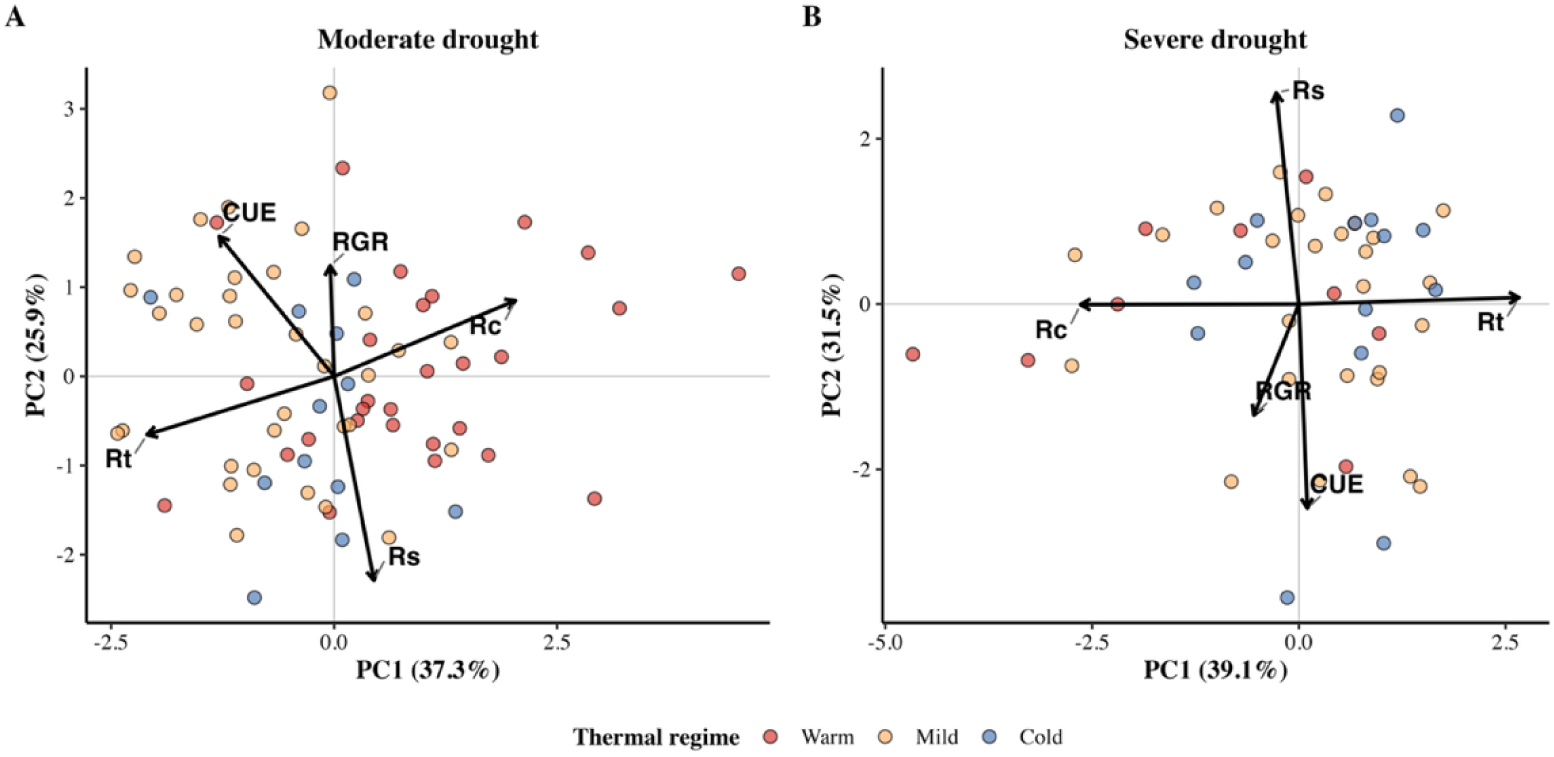
Principal component analysis of physiological resistance (*R_t_*), recovery capacity (*R_c_*), resilience (*R_s_*), post-stress relative growth rate (RGR), and carbon use efficiency (CUE) under moderate (A) and severe (B) drought stress. Resilience indices were log-transformed before analysis, and all variables were standardized. Points represent individual experimental units and are colored according to thermal regime (Warm, Mild, and Cold). Arrows represent variable loading vectors on the first two principal components.

*R_t_* and *R_c_* loaded in opposite directions along PC1, whereas *R_s_* was separated from RGR and CUE along PC2. Under severe drought stress, PC1 and PC2 explained 39.1% and 31.5% of the total variation, respectively. Resistance and recovery again loaded in opposite directions along PC1, whereas *R_s_* and CUE were strongly separated along PC2, with RGR showing a weaker loading in the direction of CUE.

### 3.4 Physiological predictors of post-drought growth vary across environmental contexts

Given the observed decoupling between physiological resilience and structural growth (Figures 7 and 8), Partial Least Squares (PLS) regression was used to examine whether recovery-phase physiological traits were associated with post-stress RGR. Net photosynthesis (*A_n_*), stomatal conductance (*g_s_*), and intrinsic water-use efficiency (iWUE) were evaluated separately across the nine combinations of thermal regime and water-treatment history (Figure 7). Predictor importance varied substantially among environmental contexts. iWUE had the highest VIP score in six of the nine models, including all three water-treatment histories under Cold thermal regime. In contrast, *g_s_* was the leading predictor under Warm well-watered conditions, *A_n_* under Warm severe drought, and both *g_s_* and *A_n_* exceeded the VIP=1 threshold under Cold moderate drought. Model explanatory power was generally modest (*R^2^* = 0.013-0.231), indicating that these patterns represent context-dependent differences in relative predictor importance rather than evidence for a single physiological driver of post-drought growth.

**Figure 7.**
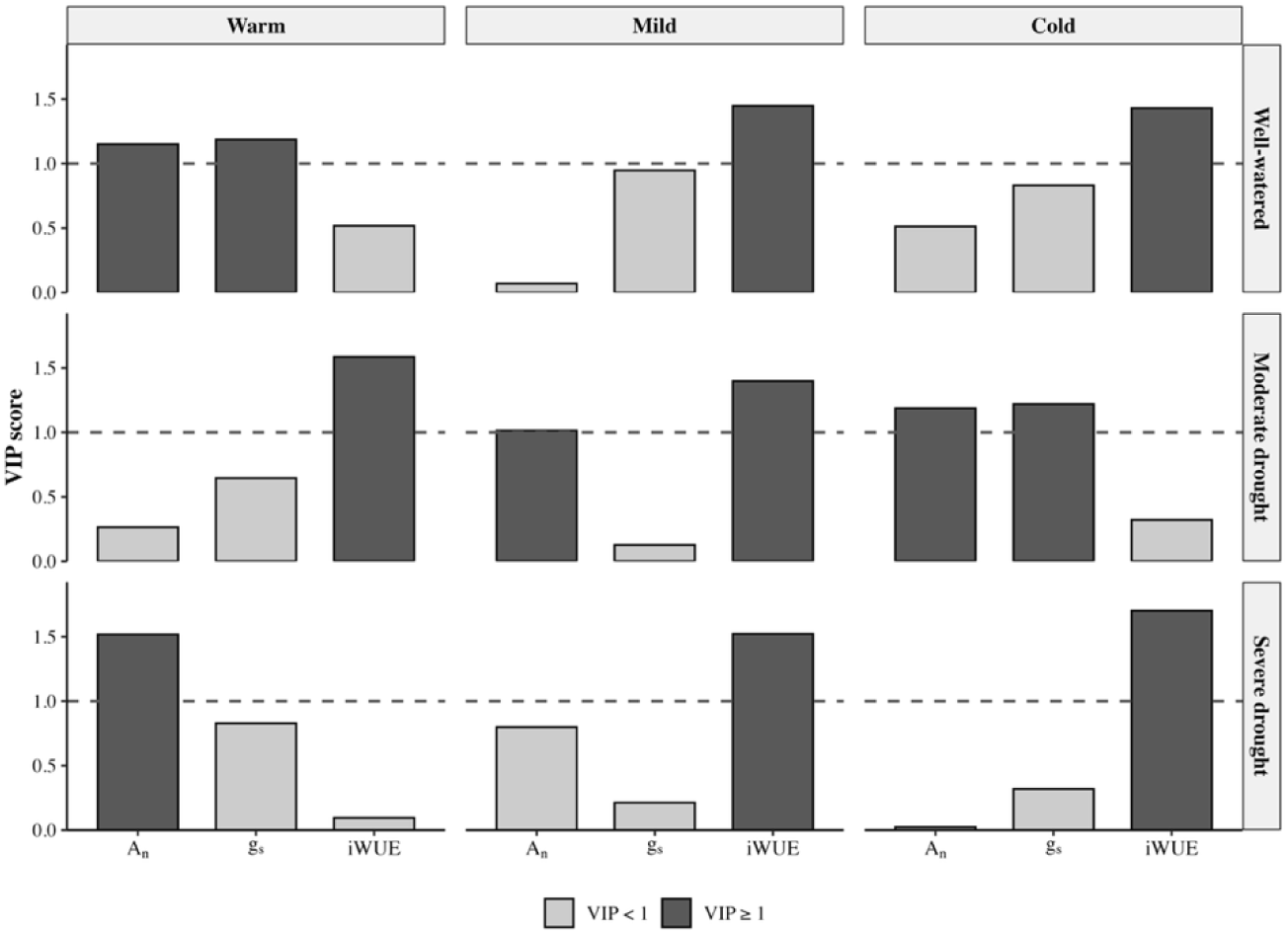
Variable importance in projection (VIP) scores for recovery-phase physiological predictors of post-stress relative growth rate across thermal regimes and water treatments histories. Predictors included net photosynthesis (*A_n_*), stomatal conductance (*g_s_*,), and intrinsic water-use efficiency (iWUE). The dashed line indicates the VIP = 1 threshold; dark bars denote VIP ≥ 1.

**Figure 8.**
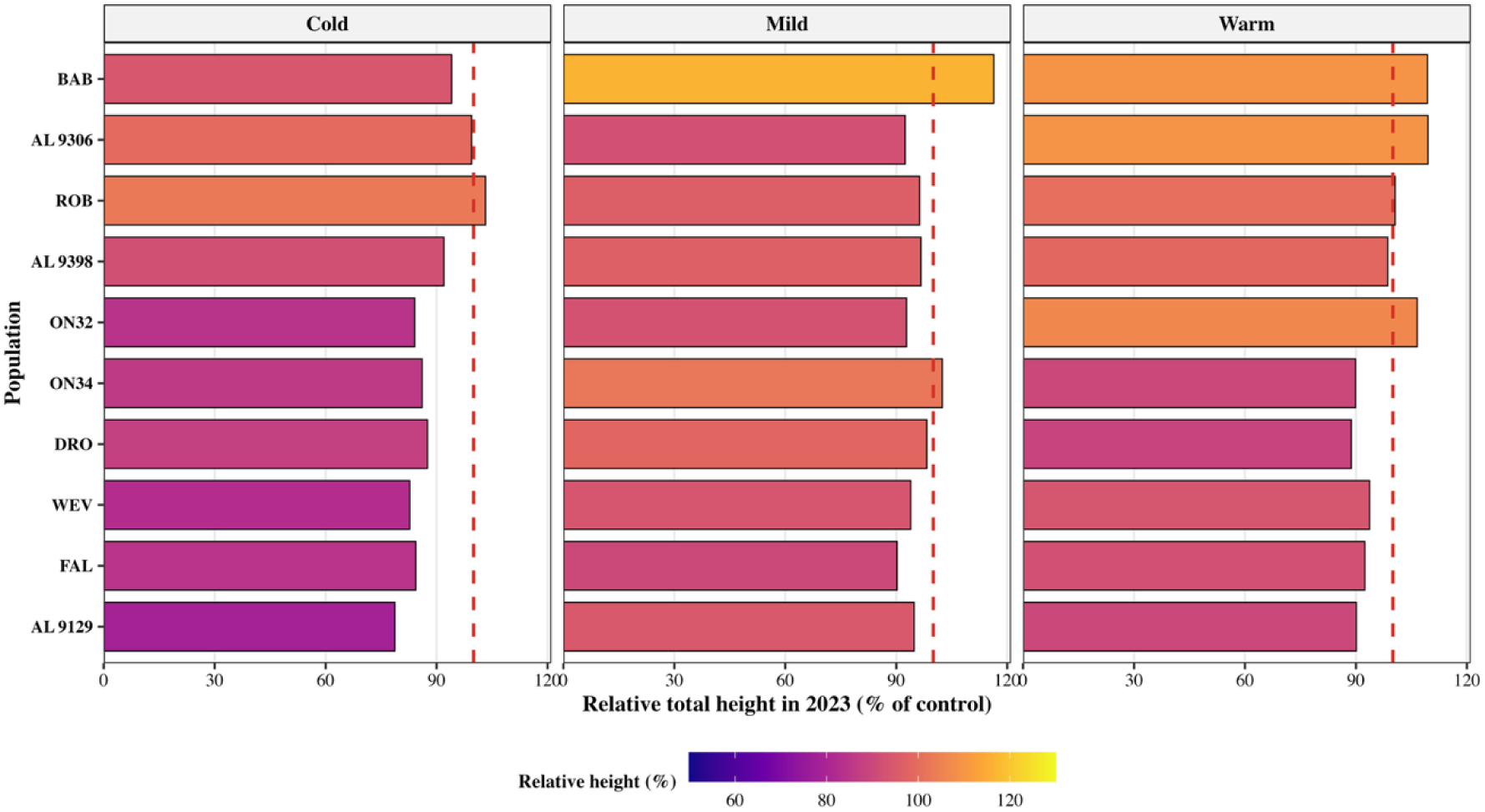
Relative total height of white spruce populations in 2023 following severe drought stress, expressed as a percentage of corresponding well-watered control within each thermal regime. The dashed line (100%) indicates parity with the corresponding well-watered control.

### 3.5 Structural resilience and legacy effects of drought stress

Analysis of cumulative growth variables revealed persistent effects of drought history and thermal environment on structural performance (Table 4). Population effects were highly significant for total seedling height and terminal shoot growth in both years of the experiment (all *P* < 0.001), consistent with substantial variation in growth potential among provenances. Water regime significantly affected total height in both 2022 (*P* = 0.002) and 2023 (*P* < 0.001) growing seasons, indicating that differences associated with previous water-treatment conditions remained evident during recovery.

**Table 4.** Linear mixed-effects models for total seedling height and terminal shoot length measured at the end of the 2022 and 2023 growing seasons.

|  |  | Total height 2022 |  | Total height 2023 |  | Terminal shoot 2022 |  | Terminal shoot 2023 |  |
| **Source of variation** | df | F-value | *P* | F-value | *P* | F-value | *P* | F-value | *P* |
|---|---|---|---|---|---|---|---|---|---|
| Temperature (T) | 2 | 2.17 | 0.116 | 15.76 | **0.001\*\*** | 8.66 | **0.017\*** | 24.08 | **0.001\*\*** |
| Population (Pop) | 9 | 22.19 | **<0.001\*\*\*** | 27.17 | **<0.001\*\*\*** | 6.85 | **<0.001\*\*\*** | 9.16 | **<0.001\*\*\*** |
| Water Regime (W) | 2 | 6.14 | **0.002\*\*** | 8.68 | **<0.001\*\*\*** | 2.93 | 0.055 | 3.48 | **0.032\*** |
| T × Pop | 18 | 2.85 | **<0.001\*\*\*** | 2.46 | **0.001\*\*** | 0.89 | 0.587 | 1.18 | 0.275 |
| T × W | 4 | 1.82 | 0.125 | 1.88 | 0.114 | 1.77 | 0.135 | 0.77 | 0.545 |
| Pop × W | 18 | 0.73 | 0.782 | 1 | 0.463 | 0.27 | 0.999 | 1.25 | 0.222 |
| T × Pop × W | 36 | 0.57 | 0.977 | 0.74 | 0.864 | 0.79 | 0.804 | 0.89 | 0.645 |

F-values and P-values are derived from Type III ANOVA. Asterisks denote statistical significance (\**P* < 0.05, \*\**P* < 0.01, \*\*\**P* < 0.001).

Temperature effects on structural growth differed between the two measurement years. Temperature did not significantly affect total height at the end of 2022 growing seasons (*P* = 0.116) but had a significant effect in 2023 (*P* = 0.001). Temperature significantly affected terminal shoot growth in both 2022 (*P* = 0.017) and 2023 (*P* = 0.001). Furthermore, significant Temperature × Population interactions for total height in both years (2022: *P* < 0.001; 2023: *P* = 0.001) indicate that population differences in total height varied across thermal environments.

Relative total height in 2023 varied among populations and thermal regimes (Figure 8). Under the Cold thermal regime, most populations remained below the corresponding well-watered controls, with ROB slightly exceeding and AL9306 approaching control height. In contrast, populations grown under the Mild and Warm thermal regimes exhibited a broader range of responses, with some populations reaching or exceeding the corresponding controls.

Several populations, including BAB and AL9306, reached or exceeded the height of their corresponding well-watered controls under water conditions, whereas responses remained more variable among other Population × Thermal regime combinations. Overall, growth responses during recovery varied among populations, thermal regimes, and water-treatment histories, and were consistent with persistent effects of drought stress history on subsequent structural performance.

### 3.6 Climatic origin showed trait-specific associations with post-drought recovery performance

To evaluate whether post-drought recovery was associated with climatic origin, recovery-related traits were examined in relation to mean annual temperature (MAT) at seed origin. Across thermal regimes, MAT was not significantly associated with post-stress RGR or iWUE (Figure 9), whereas a negative relationship was observed for CUE under the Warm regime (R² = 0.505, *P* = 0.021). However, this relationship did not remain significant after Benjamini–Hochberg correction for the nine comparisons (q = 0.192). Coefficients of determination were generally low to moderate, indicating that MAT at seed origin was not consistently associated with post-drought recovery traits.

**Figure 9.**
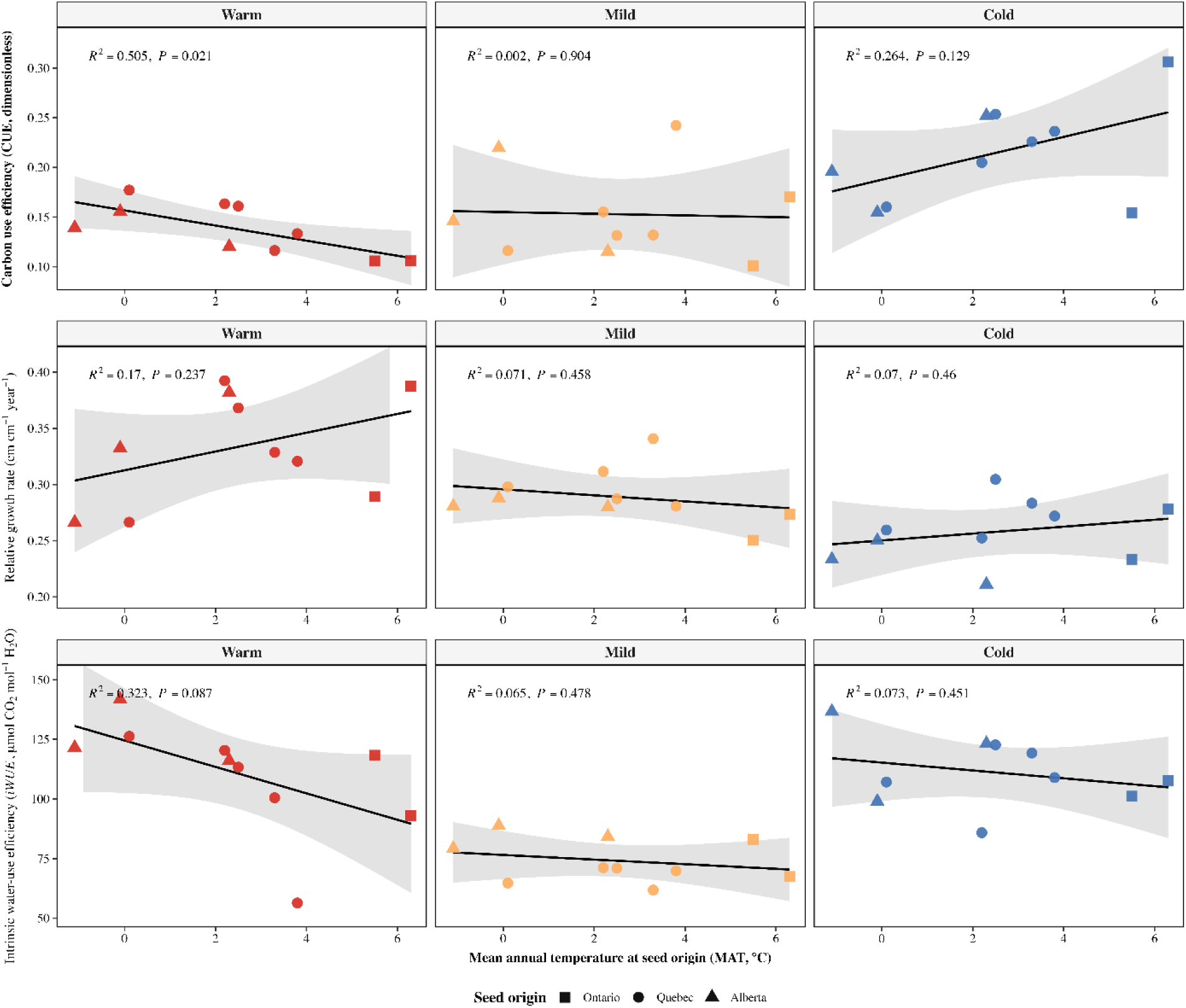
Relationships between mean annual temperature (MAT) at seed origins and carbon use efficiency (CUE), post-stress relative growth rate (RGR), and intrinsic water-use efficiency (iWUE) during recovery following severe drought across three greenhouse thermal regimes (Warm, Mild, and Cold). Points represent population means within each thermal regime, and solid lines represent thermal regime specific linear regressions with shaded 95% confidence intervals. Reported P-values are unadjusted for multiple comparisons.

In contrast, recovery-phase iWUE was negatively associated with mean annual precipitation (MAP) at seed origin (R² = 0.649, *P* = 0.0049; Figure 10), indicating that populations from drier origins tended to exhibit higher iWUE during recovery following severe drought. Population means were calculated by equally weighting the three thermal regimes.

**Figure 10.**
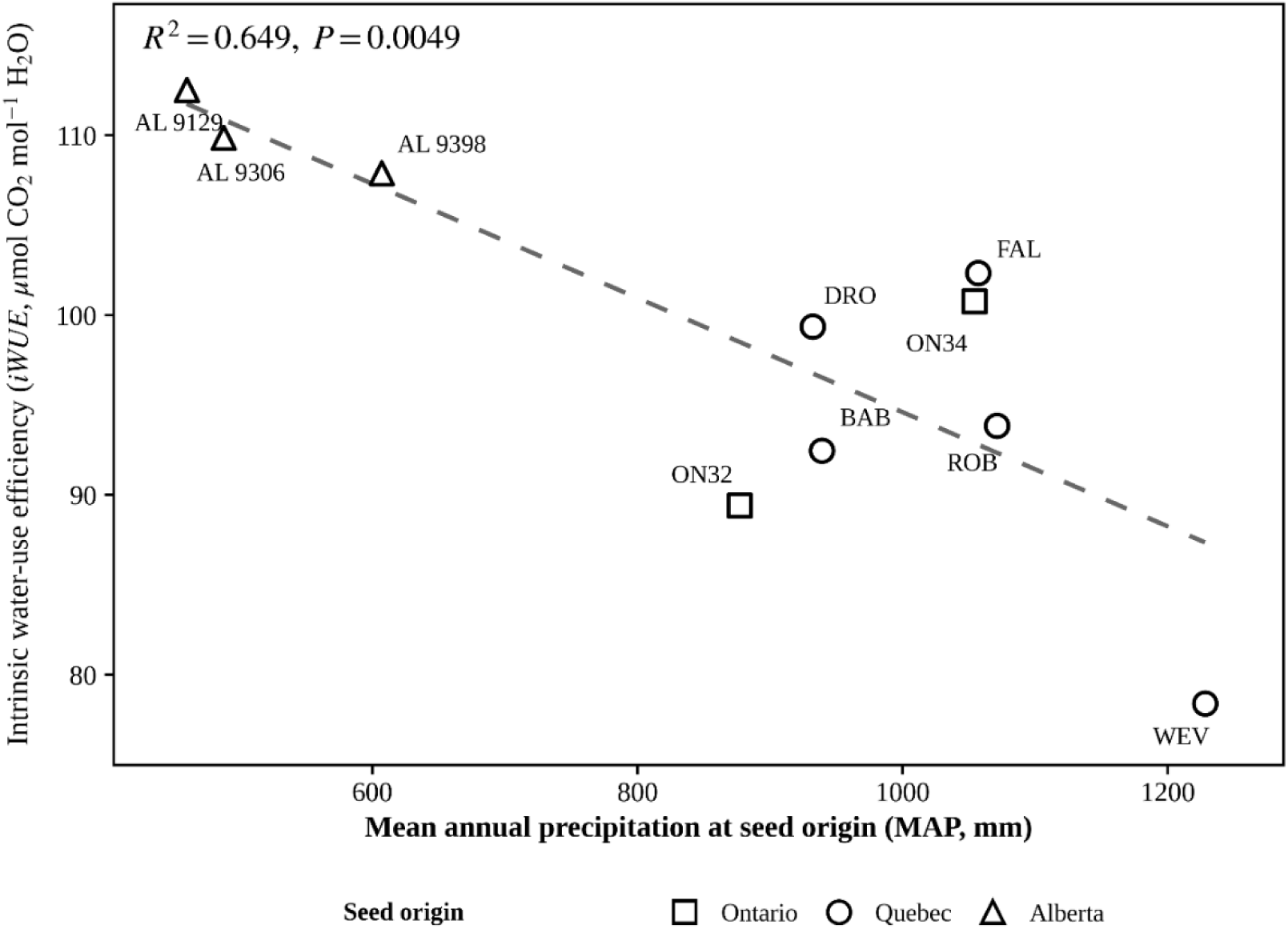
Relationship between mean annual precipitation (MAP) at seed origin and recovery-phase intrinsic water-use efficiency (iWUE) following severe drought. Points represent population means averaged with equal weighting across thermal regimes; the dashed line shows the linear regression fit.

When analyzed separately by thermal regime, negative relationships were observed under Warm (R² = 0.419, *P* = 0.043) and Mild conditions (R² = 0.430, *P* = 0.040), whereas the relationship was weaker and non-significant under Cold conditions (R² = 0.080, *P* = 0.427; Supplementary Figure S2). These separate regressions do not establish significant differences among thermal regimes.

Additional analyses revealed negative associations between recovery-phase iWUE and growing-season precipitation (R² = 0.492, *P* = 0.024), and positive associations with latitude (R² = 0.570, *P* = 0.012) and westward longitude (R² = 0.587, *P* = 0.010; Supplementary Figure S3). Relationships with January temperature and the annual heat-moisture index were not statistically significant.

## 4. Discussion

### 4.1 Severe drought constrained physiological performance, while recovery trajectories varied among populations

Our results support the view that drought resilience in long-lived conifers is better understood as a temporal process than as a single measure of performance during drought. In our study, severe drought stress imposed a strong common physiological constraint across white spruce populations, with water regime explaining most of the variation in net photosynthesis, stomatal conductance, dark respiration, and carbon-use efficiency during the 2022 stress phase. Despite the strong physiological constraint imposed by severe drought, population effects were also detected during the stress phase. Recovery-phase measurements provided complementary information on physiological trajectories among populations.

This pattern is consistent with resilience frameworks that distinguish resistance during disturbance from recovery after disturbance. Lloret et al. (2011) formalized these components using tree-ring growth indices. Our results extend this perspective to seedling physiology by showing that severe drought stress reduced physiological performance across populations, whereas the recovery phase provided complementary information on population-specific physiological responses.

Previous studies have shown that resistance and recovery can follow quite contrasting trajectories (Depardieu et al., 2020, 2024; Laverdière et al., 2022), and that reduced recovery may be more strongly associated with long-term decline and mortality than reduced resistance alone (Gazol et al., 2018; DeSoto et al., 2020). Although our study focused on seedling gas exchange rather than adult tree-ring growth or mortality, the comparison is conceptually relevant because recovery-related variation may reveal dimensions of drought response that remain obscured during the stress phase itself.

The temporal dimension of recovery is particularly important for interpreting our findings. Studies with greater temporal resolution have revealed nonlinear recovery trajectories, drought legacies, and temporal variability that may be overlooked in short-term assessment (Marchand et al., 2025; Ovenden et al., 2021), while, recent evidence highlights the influence of disturbance history on tree responses to hotter more severe droughts (Serra-Maluquer et al., 2026).

Studies of white spruce provide important context for this interpretation. Depardieu et al. (2020, 2024), Laverdière et al. (2022) and Soro et al. (2023a) reported substantial adaptive genetic variation at various ages for drought-related response and long-term growth resilience among white spruce populations, and also among half-sib families within populations, among man-made polycross families and among clonal lines, all of which support the view that drought response has a strong genetic basis in this species. Similarly, recovery was more heritable than resilience and more genetically correlated to cumulative growth traits many years after drought stress (Depardieu et al., 2020, 2021, 2024; Laverdière et al., 2022). On the other hand, Sang et al. (2019) found population differentiation in some resistance and recovery parameters but also reported broadly similar post-drought growth and resilience metrics among their sampled populations, suggesting that adaptive differentiation in white spruce is trait- and context-dependent. Benomar et al. (2018) likewise found limited evidence for genetic differentiation in thermal acclimation of photosynthesis and respiration between northern and southern white spruce seed sources, though drought response was not studied. However, significant adaptative variation in photosynthetic efficiency at the juvenile stage in both the greenhouse and field was reported, in absence of drought or thermal stress (Benomar et al., 2015, 2016). Taken together, these studies suggest that population differentiation in white spruce may not always be expressed as large differences in growth performance during the stress itself, but instead depends on the sampling of populations and their genetic structure, the specific traits measured, the developmental stage, the environmental conditions of testing, and the recovery interval tested.

Under our controlled drought × temperature framework, population differences were observed during both stress and recovery, while recovery-phase measurements provide complementary information on population-specific physiological trajectories. Previous studies have also documented genetic and physiological variation in drought-related responses in white spruce (Depardieu et al., 2020, 2024; Laverdière et al., 2022). Moderate drought stress reduced physiological performance relative to well-watered conditions but did not reveal significant pairwise population differences in *A*ₙ or *g*ₛ were detected under severe drought stress. Under greenhouse conditions for two consecutive years, Soro et al. (2023a,b) found more genetic variation among white spruce clonal lines under moderate drought stress treatment compared to severe stress. This suggests a limit to the genetic adaptative capacity of white spruce when environmental stress increases over a certain threshold and without a recovery phase between stresses. Together with important impacts on wood specific conductivity and anatomical traits, this impedes growth severely after two years of severe drought stress (Soro et al., 2023b). Importantly, in the present study, the influence of growth temperature differed between the stress and recovery components of drought response: physiological responses to water limitation during the stress phase were temperature dependent, whereas recovery capacity and long-term physiological resilience showed no consistent thermal-regime effect across drought severity. These observations do not imply that populations lacked adaptive genetic variation; rather, they highlight the context dependence of physiological responses to drought and subsequent recovery.

### 4.2 Resistance and recovery provide complementary insights into population drought responses

The evaluation of drought stress resilience depends strongly on which component of resilience is examined. Resistance reflects the ability to maintain function during stress, whereas recovery captures the capacity to restore performance following stress release. Resilience, in turn, integrates the magnitude of drought-induced change and the extent of subsequent recovery. Our results indicate that resistance and recovery measurements provided complementary information on population-level drought responses. Although recovery-related measurements described temporal physiological trajectories, the recovery and resilience indices did not demonstrate consistently stronger population differentiation than stress-phase measurements.

These observations are generally consistent with those in which more mature white spruce of diverse nature experienced severe droughts in long-term field tests (Depardieu et al., 2020, 2024; Laverdière et al., 2022). This indicates that well designed controlled experiments of young trees, such as conducted here, can deliver much useful information on genetic adaptation to abiotic stress when long-term field tests are not available, as is often the case for many tree species or when additional populations must be tested. Also, these observations align well with the framework proposed by Lloret et al. (2011), who emphasized that resistance, recovery, and resilience represent complementary but distinct components of response to disturbance rather than interchangeable measures of drought tolerance. Subsequent conceptual syntheses have reinforced this view, arguing that resilience cannot be adequately characterized by a single metric because disturbance impact and post-disturbance recovery may vary independently (Ingrisch and Bahn, 2018; Schwarz et al., 2020). In our study, population effects were detected for several stress-phase traits, whereas recovery and resilience indices showed more limited population main effects (Tables 2 and 3). Nevertheless, recovery-phase measurements provided complementary temporal information. Following rewatering, populations showed varying physiological trajectories. Recovery integrates multiple physiological and structural processes involved in restoring function after drought, including carbon balance, hydraulic performance, and resource allocation (Gessler et al., 2020; Trugman et al., 2018). Because these processes operate over different timescales during the post stress period, recovery may reveal variation that remains partially hidden during the drought event itself.

Evidence from broader forest studies supports the view that resistance and recovery provide complementary information about drought responses. Large-scale analyses have shown that resistance and recovery frequently follow contrasting patterns and may even be negatively associated, indicating that tree populations may adopt different strategies for coping with drought (Gazol et al., 2017, 2018). This trend also holds at the intraspecific level; for instance, white spruce families within populations that adopted different coping strategies in the face of drought stress (Depardieu et al., 2024). Similarly, studies of Mediterranean pine forests demonstrated that resistance, recovery, and resilience can respond differently to drought severity, stand structure, and disturbance history (Serra-Maluquer et al., 2018). Together, these findings reinforce the importance of considering recovery as a distinct dimension of drought response rather than treating resistance as a proxy for overall resilience. More generally, previous studies have shown substantial intraspecific variation in adaptive traits among white spruce populations (Analy et al., 2026; Depardieu et al., 2020, 2021, 2024; Li et al., 1993, 1997), although the expression of this variation is often trait-dependent and environmentally contingent (Benomar et al., 2018, 2022; Sebastian-Azcona et al., 2018). Collectively, these findings indicate that post-drought recovery trajectories provide complementary information about population-level drought responses that cannot be captured by peak-stress measurements alone.

### 4.3 Physiological recovery and post-drought growth were only partially coupled

Recovery following drought is often evaluated through the restoration of physiological function, yet recovery of gas exchange does not necessarily translate into proportional post-drought growth. In our study, stronger physiological recovery was not consistently associated with higher post-drought relative growth rates (RGR), indicating that physiological recovery and post-drought response represented related but distinct dimensions of the drought response. The weak association between physiological resilience and RGR suggests that restoration of carbon assimilation alone was insufficient to explain variation in post-drought growth performance among populations. Although photosynthesis provides the carbon required for growth, carbon acquired following drought release may be allocated among competing demands, including maintenance, reserve replenishment, tissue repair, hydraulic recovery, and new growth (Hartmann and Trumbore, 2016; Trugman et al., 2018).

Several studies have documented partial decoupling between physiological recovery and growth following drought. Galiano et al. (2011) showed that post-drought recovery depended not only on photosynthetic restoration but also on canopy condition and carbon reserves, whereas Trugman et al. (2018) proposed that carbon allocation is often prioritized toward repair and replacement of drought-damaged hydraulic tissues before investment in new growth. Likewise, Körner (2015) argued that under water-, temperature-, or nutrient-limited conditions, tree growth is frequently limited by sink activity rather than carbon supply alone, meaning that increases in photosynthesis do not necessarily result in proportional biomass accumulation. Together, these studies suggest that restored source activity may precede full recovery of growth processes, consistent with the weak association between physiological resilience and RGR observed in our study.

Persistent drought legacies have been documented across forest ecosystems, with growth reductions continuing after drought release despite improvements in environmental conditions (Anderegg et al., 2018; Mood et al., 2021). Physiological and structural components of recovery can also follow different temporal trajectories, with physiological adjustment preceding full structural recovery (Depardieu et al, 2024; Hikino et al., 2026; Miller et al., 2023). Such patterns are consistent with our results, suggesting that post-drought growth integrates processes and legacy effects extending beyond instantaneous physiological performance.

The pattern observed in white spruce is particularly informative because it emerged under controlled drought conditions and temperature treatments, where environmental variation was minimized. Although previous studies have demonstrated substantial intraspecific variation in growth, physiology, and adaptive traits within white spruce populations (Benomar et al., 2015, 2016; Depardieu et al., 2020, 2024; Li et al., 1993, 1997; Otis Prud’homme et al., 2018; Villeneuve et al., 2016), relatively few studies have explicitly examined whether physiological recovery predicts structural recovery following drought stress. Our results suggest that post-drought growth performance cannot be inferred solely from the recovery of gas-exchange function.

Taken together, our findings indicate that physiological recovery and post-drought growth were only partially coupled in our experiment. Recovery of gas-exchange function alone did not fully explain variation in RGR, suggesting that additional processes involved in carbon allocation, sink activity, tissue rebuilding, and drought legacy effects may also contribute to post-drought growth. However, because RGR captures only one dimension of structural recovery, the observed weak association should not be interpreted as evidence that physiological and structural resilience are independent. Rather, it highlights the multidimensional nature of drought recovery and the value of integrating physiological and growth-related traits when assessing resilience in white spruce.

### 4.4 Physiological associations with post-drought growth depend on thermal and drought history

The partial decoupling between physiological resilience and post-drought growth raises the question of which physiological traits were most closely associated with post-drought growth recovery. In our study, PLS analysis indicated that predictor importance varied among thermal regimes and water-treatment histories. Intrinsic water-use efficiency (iWUE) had the highest VIP score in six of the nine models, but its importance was not consistent across all treatment combinations. Thus, rather than identifying a single physiological predictor of post-drought growth, these results indicate that associations between recovery physiology and subsequent growth were context dependent.

The frequent prominence of iWUE is consistent with its role as an integrative measure of carbon–water balance. Recent global analyses have shown that iWUE responds strongly to atmospheric and soil water stress, particularly through changes in vapor pressure deficit and stomatal regulation (Depardieu et al., 2024; Wang et al., 2026). More broadly, studies of tree water use and resilience have emphasized that coordination between carbon acquisition and water conservation is a key determinant of plant performance under environmental stress (Depardieu et al., 2014; Gessler et al., 2020, 2024; Pappas et al., 2016, 2020; Petrík et al., 2023). However, the relative importance of iWUE varied among thermal regimes and water-treatment histories, and its prominence should not be interpreted simply as an indicator of drought tolerance or productivity.

Relationships between iWUE and growth are often context dependent because increased water-use efficiency may result from stomatal restriction rather than enhanced carbon gain (Petrík et al., 2023). In white spruce, Depardieu et al. (2024) documented contrasting physiological strategies under extreme drought, highlighting that changes in water use efficiency may not corresponded directly to growth performance. Likewise, Pita et al. (2005) and Forner et al. (2018) showed that increases in water-use efficiency do not necessarily translate into greater growth performance and may instead reflect conservative water-use strategies. Consequently, the association between iWUE and post-drought RGR observed here should be interpreted within the specific thermal and drought-history contexts examined, rather than as evidence of a universal relationship between higher iWUE and greater growth.

The contrast between iWUE and its underlying component traits is particularly informative. The context-dependent importance of iWUE is consistent with physiological studies showing that water-use efficiency can vary through multiple pathways, including enhanced photosynthetic capacity, reduced water loss, and internal carbon-use processes (Depardieu et al., 2024; Flexas et al., 2010). Evidence from tree studies further supports the importance of carbon–water balance for drought response while also demonstrating that the ecological significance of iWUE depends on species identity, stress intensity, and the physiological mechanisms underlying variation in water-use efficiency (Jia et al., 2022; Szejner et al., 2025).

Taken together, these results indicate that physiological correlates of post-drought growth were contingent on thermal regime and prior drought history. Although iWUE was frequently among the most influential predictors and had the highest VIP score in six of nine PLS models, no single physiological trait consistently dominated across all treatment combinations. These context-dependent associations suggest that post-drought growth in white spruce is associated with multiple aspects of recovery physiology whose relative importance change with environmental conditions and stress history.

### 4.5 Climate-of-origin associations with recovery were traits-specific

Associations between recovery traits and climatic variables at seed origin were trait-specific. While MAT showed generally weak relationships with recovery traits, MAP was negatively associated with recovery-phase iWUE, suggesting that populations from drier origins tended to exhibit higher iWUE during recovery. Importantly, these findings should not be interpreted as evidence against local genetic adaptation. Rather, they indicate that variation in the recovery traits examined here cannot be explained by coarse climate-of-origin variables alone. Recovery responses may also reflect the combined effects of phenotypic plasticity, genotype-by-environment interactions, and trait-specific adaptive variation (Nicotra et al., 2010). Previous studies have also documented genetic and physiological variation in drought-related responses in white spruce, although they examined different traits and experimental conditions (Depardieu et al., 2020, 2024). Similarly, Benomar et al. (2018) found limited evidence for local genetic differentiation in the thermal acclimation of photosynthesis and respiration between northern and southern seed sources, but their analysis did not consider drought-stress response. Together, these findings suggest that physiological responses may not consistently track broad climatic gradients at seed origin, and that such relationships may depend on the geographical breadth of population sampling and the specific abiotic stressor analyzed. Given the limited number of seed sources and the correlation among geographic and climatic variables, these associations should be interpreted cautiously.

These trait-specific climate-of-origin associations should be considered alongside adaptive signals reported for other white spruce traits. Previous studies have documented strong population differentiation and adaptive variation in drought resilience (Depardieu et al., 2020, 2024), cold hardiness (Sebastian-Azcona et al., 2018), and phenology (Analy et al., 2026; Casmey et al., 2022; Li et al., 1993, 1997). Together, these findings suggest that local adaptation in white spruce is highly trait dependent (Des Roches et al., 2018). Genomic studies further support this interpretation, indicating a highly polygenic architecture in which numerous loci of relatively small effect contribute to adaptation across environmental gradients (Hornoy et al., 2015; Namroud et al., 2008). Phenotypic plasticity may contribute substantially to this complexity (Depardieu et al, 2024). Differences in phenological stage at drought onset may also have contributed to population-specific responses, as variation in shoot development was not explicitly accounted for in these analyses. Reciprocal transplant experiments have shown that current environmental conditions can exert stronger effects on trait expression than provenance origin, highlighting the importance of phenotypic plasticity (Zacharias et al., 2022, 2025). This trend is in line with previous heritability estimates obtained for various adaptive traits such as phenology and drought response, which are usually below 0.5 (Depardieu et al., 2020; Laverdière et al., 2022; Li et al., 1993; Soro et al., 2023a, 2023b). Seed transfer studies likewise indicate that populations may be more adapted to local temperature or thermal regimes without necessarily exhibiting equivalent adaptation to precipitation or moisture conditions (Andalo et al., 2005; Beaulieu et al, 2004; Li et al., 1997). Furthermore, while growth can vary along climatic gradients, functional traits such as photosynthesis may show (Benomar et al., 2015, 2016) or lack (Otis Prud’homme et al., 2018) significant seed-source effects, depending on the environmental uniformity of testing conditions. Under particularly extreme stressors, such as severe late-spring frosts, extreme environmental conditions may also mask expected provenance differences associated with local adaptation (Benomar et al., 2022).

Recent genomic studies further refine this narrative. Laverdière et al. (2022) reported significant heritability for several drought-response traits but generally weak genetic correlations with conventional growth traits, although some phenotypic associations between recovery-related traits and cumulative growth were detected. These findings suggest that adaptive responses to water limitation involve partially independent genetic architectures (Depardieu et al., 2024; Laverdière et al., 2022). Overall, our results emphasize that recovery physiology in white spruce reflects an interplay of environmental conditions, phenotypic plasticity, polygenic background, and trait-specific adaptation with climate-of-origin associations that vary among traits. Long-term growth performance may therefore be related to certain components of drought recovery, although such relationships depend on the traits and timescales considered (Laverdière et al., 2022).

### 4.6 Implications for provenance evaluation and climate-adaptive forestry

Climate-adaptive forestry increasingly requires evaluation frameworks that extend beyond growth performance alone and consider the processes governing recovery following climatic stress (Benomar et al., 2022; Gessler et al., 2020; Ingrisch and Bahn, 2018). Our results show that recovery-phase physiological measurements provided complementary information on population variation that was not fully reflected by post-drought growth, while associations with climatic origin differed among traits. These findings suggest that recovery-related physiological traits may provide a valuable complementary dimension for evaluating provenance performance under increasing climatic variability. This perspective is particularly relevant to assisted migration and climate-based seed transfer, where deployment decisions must account for both current adaptation and uncertainty in future environmental conditions (Aitken and Bemmels, 2016; Benomar et al., 2022; Boisvert-Marsh et al., 2022; Pedlar et al., 2012). Recent seed-transfer modelling studies in white spruce likewise emphasize the importance of accounting for adaptive variation among seed sources when developing assisted migration strategies under future climates (Analy et al., 2026; Benomar et al., 2026). The negative association between seed-origin MAP and recovery-phase iWUE suggests that precipitation may provide complementary information to temperature when evaluating seed sources for drought-prone environments. However, higher iWUE does not necessarily indicate greater drought tolerance or growth performance. Because climate-of-origin associations varied among recovery traits, relying exclusively on climatic similarity between seed source and planting site may overlook relevant variation in recovery physiology. Our findings also highlight the value of adopting a multi-trait framework for provenance evaluation. Previous studies have demonstrated substantial variation among white spruce seed sources in growth and deployment potential (Otis Prud’homme et al., 2018; Villeneuve et al., 2016), as well as trade-offs among growth, survival, and cold hardiness (Sebastian-Azcona et al., 2018). Our results add a complementary dimension to this framework by showing that long-term physiological resilience was not significantly associated with post-drought relative growth rate under either drought treatment, indicating partial decoupling between physiological recovery and the growth metrics examined here. Consequently, provenance evaluation based exclusively on productivity metrics may overlook biologically relevant variation in the capacity to recover following severe stress.

The increasing frequency and severity of climatic extremes (IPCC, 2023) further support the consideration of recovery processes in provenance evaluation. Responses to drought episodes and other severe climatic conditions can differ substantially among populations and may not be predicted adequately from mean climatic condition at seed origin (Benomar et al., 2022; D’Orangeville et al., 2025). Therefore, our findings suggest that recovery processes warrant consideration when assessing the future performance of forest reproductive material under increasingly unstable climates. However, the practical application of recovery traits in operational deployment should remain cautious. The present study was conducted under controlled drought and temperature treatments and focused on juvenile white spruce seedlings. Validation across older developmental stages, multiple field environments, natural disturbance regimes, and longer recovery periods will be necessary before recovery traits can be incorporated into operational deployment decisions. In particular, field studies comparing seed sources from dry and wet origins, including physiological measurements, growth and survival assessments, and carbon and oxygen isotope analyses (δ¹³C and δ¹⁸O) before, during, and after natural drought events, could help establish whether differences in water-use strategies translate into improved drought resilience. Nevertheless, the present study suggests that climate-adaptive forestry may benefit from integrating recovery-related physiological traits with traditional growth and survival criteria within a common evaluation framework. Such an approach may better reflect the multidimensional nature of resilience to abiotic stress factors.

## 5. Conclusion

This study examined drought resistance, recovery, and resilience across multiple white spruce populations exposed to controlled combinations of drought and temperature. Severe drought imposed a strong common physiological constraint across populations, resulting in substantial reductions in gas exchange. Drought effects on gas exchange were temperature dependent, whereas recovery capacity and long-term physiological resilience showed comparatively limited dependence on growth temperature. Population effects were detected during both drought stress and recovery, while recovery-phase measurements provided complementary information on population-specific physiological trajectories.

Together, resistance and recovery measurements provided complementary information on drought responses, supporting the view that drought resilience is best understood as a dynamic process extending beyond the period of maximum stress. At the same time, physiological recovery and post-drought relative growth were only partially coupled. Stronger restoration of physiological function was not consistently associated with higher relative growth rate, indicating that gas-exchange recovery alone did not explain the full variation in the growth response measured here. Associations between recovery-phase physiology and post-drought growth also depended on thermal regime and prior water-treatment history. Although intrinsic water-use efficiency had the highest VIP score in six of nine PLS models, no single physiological trait consistently dominated across all treatment combinations. Climate-of-origin associations varied among recovery traits, with seed-origin precipitation showing a significant negative relationship with recovery-phase iWUE, although climatic origin alone was insufficient to characterize the multidimensional nature of drought resilience.

Overall, these findings demonstrate that drought resilience in white spruce is multidimensional, and that recovery processes provide complementary information to that obtained from resistance metrics, growth measurements, or climatic provenance descriptors individually. Although further validation across field environments and developmental stages remains necessary, incorporating recovery-related traits alongside conventional growth and survival assessments may improve evaluation of provenance performance under increasing climatic variability.

## Author Contributions

AB: Data curation, formal analysis, writing – original draft, writing – review and editing.

LB: Conceptualization, methodology, writing – original draft, writing – review and editing.

JG: Funding acquisition, writing – review and editing.

SP: Conceptualization, investigation, methodology, resources, supervision, funding acquisition, writing – original draft, writing – review and editing.

JB: Conceptualization, investigation, methodology, resources, supervision, funding acquisition, writing – original draft, writing – review and editing.

ML: Conceptualization, investigation, methodology, resources, data curation, validation, supervision, project administration, funding acquisition, writing – original draft, writing – review and editing.

## Acknowledgements

We gratefully acknowledge Sylvie Carles (Ministère des Forêts, de la Faune et des Parcs, Québec), Isabelle Villeneuve (Bonnyville Forest Nursery, Alberta, Canada), and Pineneedle Farm (Ontario, Canada) for providing the seedlings used in this study and for their valuable assistance in coordinating their production and delivery.

We sincerely thank Nicole Doyon (Bechedor Nursery, Québec, Canada) for kindly providing us with the opportunity to acclimate the seedlings at the nursery.

We thank Apolline Medzey Me Sima (Faculté des sciences de l’agriculture et de l’alimentation, Univ. Laval) and François Larochelle (Faculté de foresterie, géographie et géomatique, Univ. Laval), and Nesrine Tlili (UQAT)for their assistance and technical support with greenhouse measurements.

We also thank Gilbert Éthier (Faculté des sciences de l’agriculture et de l’alimentation, Univ. Laval) for his technical support with the use and configuration of the LI-COR system.

## Conflict of interest

The author(s) declared that this work was conducted in the absence of any commercial or financial relationships that could be construed as a potential conflict of interest.

## Funding

The authors declared that financial support was received for this work and/or its publication. Funding for this project was obtained from an NSERC Alliance grant (ALLRP 560992-20) to ML, JB, SP, and JG.

## Notes

### Competing Interest Statement

The authors have declared no competing interest.

## References

Adams, H. D., Zeppel, M. J. B., Anderegg, W. R. L., Hartmann, H., Landhäusser, S. M., Tissue, D. T., … & McDowell, N. G. (2017). A multi-species synthesis of physiological mechanisms in drought-induced tree mortality. Nature Ecology & Evolution, 1(9), 1285–1291. 10.1038/s41559-017-0248-x

Aitken, S. N., & Bemmels, J. B. (2016). Time to get moving: Assisted gene flow of forest trees. Evolutionary Applications, 9(1), 271–290. 10.1111/eva.12293

Analy, C., Benomar, L., Perron, M., Godbout, J., Beaulieu, J., Bergeron, Y., … & Lamara, M. (2026). Variation in bud set phenology, autumn frost tolerance and non-structural carbohydrates among white spruce seed sources on climate-contrasted test sites: Implications for assisted migration. Frontiers in Forests and Global Change, 9, 1753580 (19p.). 10.3389/ffgc.2026.1753580

Andalo, C., Beaulieu, J., & Bousquet, J. (2005). The impact of climate change on growth of local white spruce populations in Québec, Canada. Forest Ecology and Management, 205(1–3), 169–182. 10.1016/j.foreco.2004.10.045

Anderegg, W. R. L., Konings, A. G., Trugman, A. T., Yu, K., Bowling, D. R., Gabbitas, R., Karp, D. S., Pacala, S., Sperry, J. S., Sulman, B. N., & Zenes, N. (2018). Hydraulic diversity of forests regulates ecosystem resilience during drought. Nature, 561(7724), 538–541. 10.1038/s41586-018-0539-7

Beaulieu, J., Perron, M., & Bousquet, J. (2004). Multivariate patterns of adaptive genetic variation and seed source transfer in *Picea mariana*. Canadian Journal of Forest Research, 34(3), 531–545. 10.1139/x03-224

Benomar, L., Parker, W. C., Bousquet, J., Pedlar, J., Weng, Y., Man, R., & Colombo, S. (2026). Seed transfer modeling to support assisted population migration of white spruce: Does survival and tree age matter? Forest Ecology and Management, 620, 124161 (15p.). 10.2139/ssrn.6838149

Benomar, L., Bousquet, J., Perron, M., Beaulieu, J., & Lamara, M. (2022a). Tree maladaptation under mid-latitude early spring warming and late cold spell: Implications for assisted migration. Frontiers in Plant Science, 13, 920852. 10.3389/fpls.2022.920852

Benomar, L., Elferjani, R., Hamilton, J., O’Neill, G. A., Echchakoui, S., Bergeron, Y., & Lamara, M. (2022b). Bibliometric analysis of the structure and evolution of research on assisted migration. Current Forestry Reports, 8(2), 199–213. 10.1007/s40725-022-00165-y

Benomar, L., Lamhamedi, M. S., Pepin, S., Rainville, A., Lambert, M.-C., Margolis, H. A., … & Beaulieu, J. (2018). Thermal acclimation of photosynthesis and respiration of southern and northern white spruce seed sources tested along a regional climatic gradient indicates limited potential to cope with temperature warming. Annals of Botany, 121(3), 443–457. 10.1093/aob/mcx174

Benomar, L., Lamhamedi, M. S., Rainville, A., Beaulieu, J., Bousquet, J., & Margolis, H. A. (2016). Genetic adaptation vs. ecophysiological plasticity of photosynthetic-related traits in young *Picea glauca* trees along a regional climatic gradient. Frontiers in Plant Science, 7, 48 (15p.). 10.3389/fpls.2016.00048

Benomar, L., Lamhamedi, M. S., Villeneuve, I., Rainville, A., Beaulieu, J., Bousquet, J., & Margolis, H. A. (2015). Fine-scale geographic variation in photosynthetic-related traits of *Picea glauca* seedlings indicate local adaptation to climate. Tree Physiology, 35, 864–878. doi:10.1093/treephys/tpv054

Boisvert-Marsh, L., Pedlar, J. H., De Blois, S., Le Squin, A., Lawrence, K., McKenney, D. W., Williams, C., & Aubin, I. (2022). Migration-based simulations for Canadian trees show limited tracking of suitable climate under climate change. Diversity and Distributions, 28(11), 2330–2348. 10.1111/ddi.13630

Casmey, M., Hamann, A., & Hacke, U. G. (2022). Adaptation of white spruce to climatic risk environments in spring: Implications for assisted migration. Forest Ecology and Management, 525, 120555. 10.1016/j.foreco.2022.120555

Choat, B., Jansen, S., Brodribb, T. J., Cochard, H., Delzon, S., Bhaskar, R., … & Zanne, A. E. (2012). Global convergence in the vulnerability of forests to drought. Nature, 491(7426), 752–755. 10.1038/nature11688

Davis, M. B., & Shaw, R. G. (2001). Range shifts and adaptive responses to Quaternary climate change. Science, 292(5517), 673–679. 10.1126/science.292.5517.673

Depardieu, C., Girardin, M. P., Nadeau, S., Lenz, P., Bousquet, J., & Isabel, N. (2020). Adaptive genetic variation to drought in a widely distributed conifer suggests a potential for increasing forest resilience in a drying climate. New Phytologist, 227(2), 427–439. 10.1111/nph.16551

Depardieu, C., Gérardi, S., Nadeau, S., Parent, G. J., Mackay, J., Lenz, P., Lamothe, M., Girardin, M. P., Bousquet, J., & Isabel, N. (2021). Connecting tree-rings phenotypes, genetic associations and transcriptomics to decipher the genomic architecture of drought adaptation in a widespread conifer. Molecular Ecology, 30 (16), 3898–3917. 10.1111/mec.15846.

Depardieu, C., Lenz, P., Marion, J., Nadeau, S., Girardin, M., Marchand, W., … & Isabel, N. (2024). Contrasting physiological strategies to cope with extreme drought within populations of a widespread conifer. Science of the Total Environment 923: 171174 (14p.). 10.1016/j.scitotenv.2024.171174

Des Roches, S., Post, D. M., Turley, N. E., Bailey, J. K., Hendry, A. P., Kinnison, M. T., … & Palkovacs, E. P. (2018). The ecological importance of intraspecific variation. Nature Ecology & Evolution, 2(1), 57–64. 10.1038/s41559-017-0402-5

DeSoto, L., Cailleret, M., Sterck, F., Jansen, S., Kramer, K., Robert, E. M. R., … & Martínez-Vilalta, J. (2020). Low growth resilience to drought is related to future mortality risk in trees. Nature Communications, 11(1), 545. 10.1038/s41467-020-14300-5

D’Orangeville, L., Houle, D., Duchesne, L., Phillips, R. P., Bergeron, Y., & Kneeshaw, D. (2018a). Beneficial effects of climate warming on boreal tree growth may be transitory. Nature Communications, 9(1), 3213. 10.1038/s41467-018-05705-4

D’Orangeville, L., Maxwell, J., Kneeshaw, D., Pederson, N., Duchesne, L., Logan, T., … & Phillips, R. P. (2018b). Drought timing and local climate determine the sensitivity of eastern temperate forests to drought. Global Change Biology, 24(6), 2339–2351. 10.1111/gcb.14096

D’Orangeville, L., Itter, M. S., Dos Santos, J. M., & Taylor, A. R. (2025). Can tree-rings inform assisted migration? Revisiting provenance trials across Atlantic Canada to compare local adaptation between red spruce populations. Forest Ecology and Management, 578, 122482. 10.1016/j.foreco.2024.122482

Flexas, J., Galmés, J., Gallé, A., Gulías, J., Pou, A., Ribas-Carbo, M., Tomàs, M., & Medrano, H. (2010). Improving water use efficiency in grapevines: Potential physiological targets for biotechnological improvement. Australian Journal of Grape and Wine Research, 16, 106–121. 10.1111/j.1755-0238.2009.00057.x

Forner, A., Valladares, F., Bonal, D., Granier, A., Grossiord, C., & Aranda, I. (2018). Extreme droughts affecting Mediterranean tree species’ growth and water-use efficiency: The importance of timing. Tree Physiology, 38(8), 1127–1137. 10.1093/treephys/tpy022

Galeano, E., & Thomas, B. R. (2023). Unraveling genetic variation among white spruce families generated through different breeding strategies: Heritability, growth, physiology, hormones and gene expression. Frontiers in Plant Science, 14, 1052425. 10.3389/fpls.2023.1052425

Galiano, L., Martínez-Vilalta, J., & Lloret, F. (2011). Carbon reserves and canopy defoliation determine the recovery of Scots pine 4 yr after a drought episode. New Phytologist, 190(3), 750–759. 10.1111/j.1469-8137.2010.03628.x

Gazol, A., Camarero, J. J., Anderegg, W. R. L., & Vicente-Serrano, S. M. (2017). Impacts of droughts on the growth resilience of Northern Hemisphere forests. Global Ecology and Biogeography, 26(2), 166–176. 10.1111/geb.12526

Gazol, A., Camarero, J. J., Vicente-Serrano, S. M., Sánchez-Salguero, R., Gutiérrez, E., De Luis, M., S … & Galván, J. D. (2018). Forest resilience to drought varies across biomes. Global Change Biology, 24(5), 2143–2158. 10.1111/gcb.14082

Gazol, A., Pizarro, M., Hammond, W. M., Allen, C. D., & Camarero, J. J. (2025). Droughts preceding tree mortality events have increased in duration and intensity, especially in dry biomes. Nature Communications, 16(1), 5779. 10.1038/s41467-025-60856-5

Gessler, A., Bottero, A., Marshall, J., & Arend, M. (2020). The way back: Recovery of trees from drought and its implication for acclimation. New Phytologist, 228(6), 1704–1709. 10.1111/nph.16703

Girardin, M. P., Bouriaud, O., Hogg, E. H., Kurz, W., Zimmermann, N. E., Metsaranta, J. M., … & Bhatti, J. (2016). No growth stimulation of Canada’s boreal forest under half-century of combined warming and CO_2_ fertilization. Proceedings of the National Academy of Sciences, 113(52). 10.1073/pnas.1610156113

Hartmann, H., & Trumbore, S. (2016). Understanding the roles of nonstructural carbohydrates in forest trees – from what we can measure to what we want to know. New Phytologist, 211(2), 386–403. 10.1111/nph.13955

Hikino, K., Hesse, B. D., Gebhardt, T., Hafner, B. D., Buchhart, C., Baumgarten, M., … & Grams, T. E. E. (2026). Drought legacy in mature spruce alleviates physiological stress during recurrent drought. Plant Biology, 28(3), 637–648. 10.1111/plb.70039

Hornoy, B., Pavy, N., Gérardi, S., Beaulieu, J., & Bousquet, J. (2015). Genetic adaptation to climate in white spruce involves small to moderate allele frequency shifts in functionally diverse genes. Genome Biology and Evolution, 7(12), 3269–3285. 10.1093/gbe/evv218

Ingrisch, J., & Bahn, M. (2018). Towards a Comparable Quantification of Resilience. Trends in Ecology & Evolution, 33(4), 251–259. 10.1016/j.tree.2018.01.013

IPCC - Intergovernmental Panel on Climate Change. (2023). Climate Change 2021 – The Physical Science Basis: Working Group I Contribution to the Sixth Assessment Report of the Intergovernmental Panel on Climate Change (1st ed.). Cambridge University Press. 10.1017/9781009157896

Jia, H., Guan, C., Zhang, J., He, C., Yin, C., & Meng, P. (2022). Drought effects on tree growth, water use efficiency, vulnerability and canopy health of Quercus variabilis-Robinia pseudoacacia mixed plantation. Frontiers in Plant Science, 13, 1018405. 10.3389/fpls.2022.1018405

Kannenberg, S. A., Cabon, A., Babst, F., Belmecheri, S., Delpierre, N., Guerrieri, R., … & Anderegg, W. R. L. (2022). Drought-induced decoupling between carbon uptake and tree growth impacts forest carbon turnover time. Agricultural and Forest Meteorology, 322, 108996. 10.1016/j.agrformet.2022.108996

Klenk, N. L., & Larson, B. M. H. (2015). The assisted migration of western larch in British Columbia: A signal of institutional change in forestry in Canada? Global Environmental Change, 31, 20–27. 10.1016/j.gloenvcha.2014.12.002

Körner, C. (2015). Paradigm shift in plant growth control. Current Opinion in Plant Biology, 25, 107–114. 10.1016/j.pbi.2015.05.003

Kremer, A., Ronce, O., Robledo-Arnuncio, J. J., Guillaume, F., Bohrer, G., Nathan, R., … & Schueler, S. (2012). Long-distance gene flow and adaptation of forest trees to rapid climate change. Ecology Letters, 15(4), 378–392. 10.1111/j.1461-0248.2012.01746.x

Lamhamedi, M., Lambany, G., Margolis, H., Renaud, M., Veilleux, L., & Bernier, P. Y. (2001). Growth, physiology, and leachate losses in *Picea glauca* seedlings (1+0) grown in air-slit containers under different irrigation regimes. Canadian Journal of Forest Research, 31(11), 1968–1980. 10.1139/cjfr-31-11-1968

Laverdière, J., Lenz, P., Nadeau, S., Depardieu, C., Isabel, N., Perron, M., … & Bousquet, J. (2022). Breeding for adaptation to climate change: Genomic selection for drought response in a white spruce multi-site polycross test. Evolutionary Applications, 15(3), 383–402. 10.1111/eva.13348

Li, P., Beaulieu, J., & Bousquet, J. (1993). Genetic variation in juvenile growth and phenology in a white spruce provenance-progeny test. Silvae Genetica, 42, 52–60.

Li, P., Beaulieu, J., & Bousquet, J. (1997). Genetic structure and patterns of genetic variation among populations in eastern white spruce (*Picea glauca*). Canadian Journal of Forest Research, 27(2), 189–198. 10.1139/x96-159

Lloret, F., Keeling, E. G., & Sala, A. (2011). Components of tree resilience: Effects of successive low-growth episodes in old ponderosa pine forests. Oikos, 120(12), 1909–1920. 10.1111/j.1600-0706.2011.19372.x

Lu, P., Parker, W. C., Colombo, S. J., & Skeates, D. A. (2019). Temperature-induced growing season drought threatens survival and height growth of white spruce in southern Ontario, Canada. Forest Ecology and Management, 448, 355–363

Marchand, W., Depardieu, C., Campbell, E. M., Bousquet, J., & Girardin, M. P. (2025). Long-Term Temporal Divergence in Post-Drought Resilience Decline Between Deciduous and Evergreen Tree Species. Global Change Biology, 31(7), e70330. 10.1111/gcb.70330

McDowell, N., Pockman, W. T., Allen, C. D., Breshears, D. D., Cobb, N., Kolb, T., … & Yepez, E. A. (2008). Mechanisms of plant survival and mortality during drought: Why do some plants survive while others succumb to drought? New Phytologist, 178(4), 719–739. 10.1111/j.1469-8137.2008.02436.x

Miller, T. W., Stangler, D. F., Larysch, E., Honer, H., Puhlmann, H., Schindler, D., … & Kahle, H.-P. (2023). Later growth onsets or reduced growth rates: What characterises legacy effects at the tree-ring level in conifers after the severe 2018 drought? Science of The Total Environment, 854, 158703. 10.1016/j.scitotenv.2022.158703

Mood, B. J., Bonsal, B., Howat, B., & Laroque, C. P. (2021). Multi-year white spruce drought legacies in southern Saskatchewan. Forest Ecology and Management, 491, 119144. 10.1016/j.foreco.2021.119144

Mullin, T. J., Andersson, B., Bastien, J. C, Beaulieu, J, Burdon, R. D, Dvorak, W. S, … & Yanchuk, A. (2011). Economic Importance, Breeding Objectives and Achievements. In Genetics, Genomics and Breeding of Conifers. Eds. C. Plomion, J. Bousquet, & C. Kole. CRC Press and Academic Publishers, New York. Pp. 40–127. ISBN 978-1-57808-719-8

Namroud, M-C., Beaulieu, J., Juge, N., Laroche, J., & Bousquet, J. (2008). Scanning the genome for gene single nucleotide polymorphisms involved in adaptive population differentiation in white spruce. Molecular Ecology, 17(16), 3599–3613. 10.1111/j.1365-294X.2008.03840.x

Nicotra, A. B., Atkin, O. K., Bonser, S. P., Davidson, A. M., Finnegan, E. J., Mathesius, U., … & Van Kleunen, M. (2010). Plant phenotypic plasticity in a changing climate. Trends in Plant Science, 15(12), 684–692. 10.1016/j.tplants.2010.09.008

Otis Prud’homme, G., Lamhamedi, M. S., Benomar, L., Rainville, A., DeBlois, J., Bousquet, J., & Beaulieu, J. (2018). Ecophysiology and growth of white spruce seedlings from various seed sources along a climaticg gradient support the need for assisted migration. Frontiers in Plant Science, 8, 2214. 10.3389/fpls.2017.02214

Ovenden, T. S., Perks, M. P., Clarke, T., Mencuccini, M., & Jump, A. S. (2021). Life after recovery: Increased resolution of forest resilience assessment sheds new light on post-drought compensatory growth and recovery dynamics. Journal of Ecology, 109(9), 3157–3170. 10.1111/1365-2745.13576

Pappas, C., Fatichi, S., & Burlando, P. (2016). Modeling terrestrial carbon and water dynamics across climatic gradients: Does plant trait diversity matter? New Phytologist, 209(1), 137–151. 10.1111/nph.13590

Pappas, C., Peters, R. L., & Fonti, P. (2020). Linking variability of tree water use and growth with species resilience to environmental changes. Ecography, 43(9), 1386–1399. 10.1111/ecog.04968

Pedlar, J. H., McKenney, D. W., Aubin, I., Beardmore, T., Beaulieu, J., Iverson, L., … & Ste-Marie, C. (2012). Placing forestry in the assisted migration debate. BioScience, 62(9), 835–842. 10.1525/bio.2012.62.9.10

Petrík, P., Petek-Petrik, A., Mukarram, M., Schuldt, B., & Lamarque, L. J. (2023). Leaf physiological and morphological constraints of water-use efficiency in C3 plants. AoB Plants, 15(4), plad047. 10.1093/aobpla/plad047

Pita, P., Cañas, I., Soria, F., Ruiz, F., & Toval, G. (2005). Use of physiological traits in tree breeding for improved yield in drought-prone environments. The case of Eucalyptus globulus. Forest Systems, 14(3), 383–393. 10.5424/srf/2005143-00931

R Core Team. (2025). R: A language and environment for statistical computing. R Foundation for Statistical Computing, Vienna, Austria. https://www.R-project.org/

Ribeyre, Z., Depardieu, C., Prunier, J., Pelletier, G., Parent, G.J., Mackay, J., … & Messier, C. (2025). *De novo* transcriptome assembly and discovery of drought-responsive genes in white spruce (*Picea glauca*). PLoS One, 20(1), e0316661 (28p.). 10.1371/journal.pone.0316661

Ricard, M., Caron, C., Lachance, A., Bousquet, N., & Simard, A. (2021). La migration assistée: Une option de conservation pour les espèces en situation précaire vulnérables aux changements climatiques ? Le Naturaliste canadien, 145(1), 3–20. 10.7202/1075814ar

Sang, Z., Sebastian-Azcona, J., Hamann, A., Menzel, A., & Hacke, U. (2019). Adaptive limitations of white spruce populations to drought imply vulnerability to climate change in its western range. Evolutionary Applications, 12(9), 1850–1860. 10.1111/eva.12845

Savolainen, O., Pyhäjärvi, T., & Knürr, T. (2007). Gene Flow and Local Adaptation in Trees. Annual Review of Ecology, Evolution, and Systematics, 38(1), 595–619. 10.1146/annurev.ecolsys.38.091206.095646

Schwarz, J., Skiadaresis, G., Kohler, M., Kunz, J., Schnabel, F., Vitali, V., & Bauhus, J. (2020). Quantifying growth responses of trees to drought—A critique of commonly used resilience indices and Recommendations for Future Studies. Current Forestry Reports, 6(3), 185–200. 10.1007/s40725-020-00119-2

Sebastian-Azcona, J., Hacke, U. G., & Hamann, A. (2018). Adaptations of white spruce to climate: Strong intraspecific differences in cold hardiness linked to survival. Ecology and Evolution, 8(3), 1758– 1768. 10.1002/ece3.3796

Senecal, J., Maheu, A., Boisvert-Marsh, L., Dendoncker, M., Doyon, F., Cholet, C., & Aubin, I. (2026). Tree communities face rising soil water deficits exposure under projected climate change in northern temperate forests. Ecosphere, 17(5), e70607. 10.1002/ecs2.70607

Serra-Maluquer, X., Astigarraga, J., Morales-Molino, C., & Ruiz-Benito, P. (2026). Non-stationary forest responses to hotter droughts: A temporal perspective considering the role of past legacies. Ecography, 2026(5), e07740. 10.1002/ecog.07740

Soro, A., Lenz, P., Roussel, J.-R., Larochelle, F., Bousquet, J. & Achim, A. (2023a). The phenotypic and genetic effects of drought-induced stress on apical growth, ring width, wood density and biomass in white spruce seedlings. New Forests, 54, 789–811. 10.1007/s11056-022-09939-5

Soro, A., Lenz, P., Roussel, J.-R., Nadeau, S., Pothier, D., Bousquet, J. & Achim, A. (2023b). The phenotypic and genetic effects of drought-induced stress on wood specific conductivity and anatomical properties in white spruce seedlings, and relationships with growth and wood density. Frontiers in Plant Science, 14, 1297314 (17p.). 10.3389/fpls.2023.1297314

Serra-Maluquer, X., Mencuccini, M., & Martínez-Vilalta, J. (2018). Changes in tree resistance, recovery and resilience across three successive extreme droughts in the northeast Iberian Peninsula. Oecologia, 187(1), 343–354. 10.1007/s00442-018-4118-2

Stival Sena, J., Giguère, I., Rigault, P., Bousquet, J., & Mackay, J. (2018). Expansion of the dehydrin gene family in the Pinaceae is associated with considerable structural diversity and drought-responsive expression. Tree Physiology, 38(3), 442–456. 10.1093/treephys/tpx125

Szejner, P., Martínez-García, E., Haakana, H., Heikkinen, J., Rinne-Garmston, K. T., Kilpeläinen, P., … & Lehtonen, A. (2025). Norway spruce shows stronger growth sensitivity and weaker intrinsic water-use efficiency response than Scots pine under increasing water limitation in southern Finland. Earth System Science/Response to Global Change: Climate Change. 10.5194/egusphere-2025-4994

Trugman, A. T., Detto, M., Bartlett, M. K., Medvigy, D., Anderegg, W. R. L., Schwalm, C., Schaffer, B., & Pacala, S. W. (2018). Tree carbon allocation explains forest drought-kill and recovery patterns. Ecology Letters, 21(10), 1552–1560. 10.1111/ele.13136

Van Guelder, C., Parent, G.J., Rigault, P., Prunier, J., Giguère, I., Caron, S., … & Mackay, J. (2019). The large repertoire of conifer NLR resistance genes include drougth-responsive and highly diversified RNLs. Scientific Reports, 9, 11614 (13p.). 10.1038/s41598-019-47950-7

Villeneuve, I., Lamhamedi, M. S., Benomar, L., Rainville, A., DeBlois, J., Beaulieu, J., B… & Margolis, H. (2016). Morpho-Physiological Variation of White Spruce Seedlings from Various Seed Sources and Implications for Deployment under Climate Change. Frontiers in Plant Science, 7. 10.3389/fpls.2016.01450

Wang, X., Fu, Z., Ciais, P., Wang, L., Buchmann, N., Keenan, T. F., … & Niu, S. (2026). Global distribution and changes of leaf-level intrinsic water use efficiency and their responses to water stress. Nature Communications, 17(1), 1530. 10.1038/s41467-025-68252-9

Zacharias, M., Pampuch, T., Burger, A., Trouillier, M., Würth, D., Basnet, S., … & Wilmking, M. (2025). Is local the best? Phenotypic plasticity vs local adaptation in a reciprocal transplant experiment with white spruce in Alaska. Trees, 39(3), 48. 10.1007/s00468-025-02626-w

Zacharias, M., Pampuch, T., Dauphin, B., Opgenoorth, L., Roland, C., Schnittler, M., … & Heer, K. (2022). Genetic basis of growth reaction to drought stress differs in contrasting high-latitude treeline ecotones of a widespread conifer. Molecular Ecology, 31(20), 5165–5181. 10.1111/mec.16648

