## Supplementary Figures for "Post-drought recovery reveals hidden population differentiation and trait decoupling in a widespread continental conifer"

### Supplementary Files

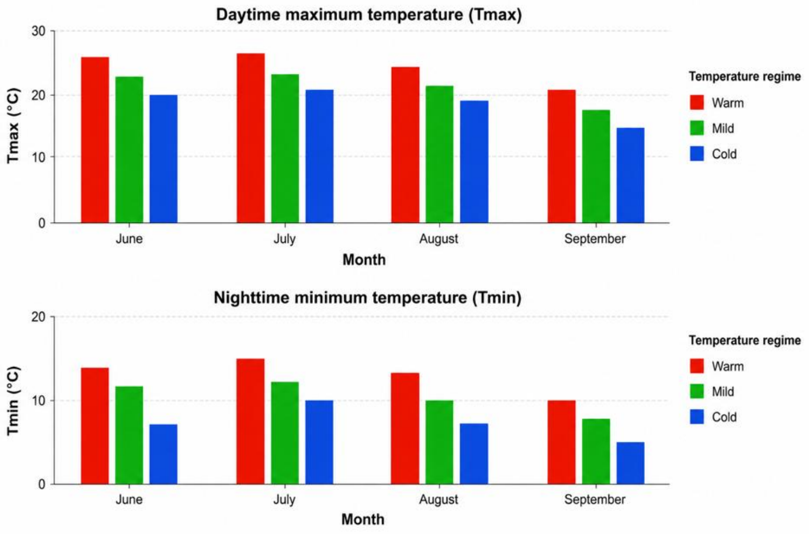



**Supplementary Figure S1.** Monthly target daytime maximum (Tmax) and nighttime minimum (Tmin) temperatures prescribed for the Warm, Mild and Cold greenhouse regimes. Mild and Cold treatments were based on regional climate average (2011-2021), whereas Warm treatment represented project mid-century climatic conditions derived from CMIP5 simulations (approximately 2051). Thermal regimes are presented from warmest to coldest.

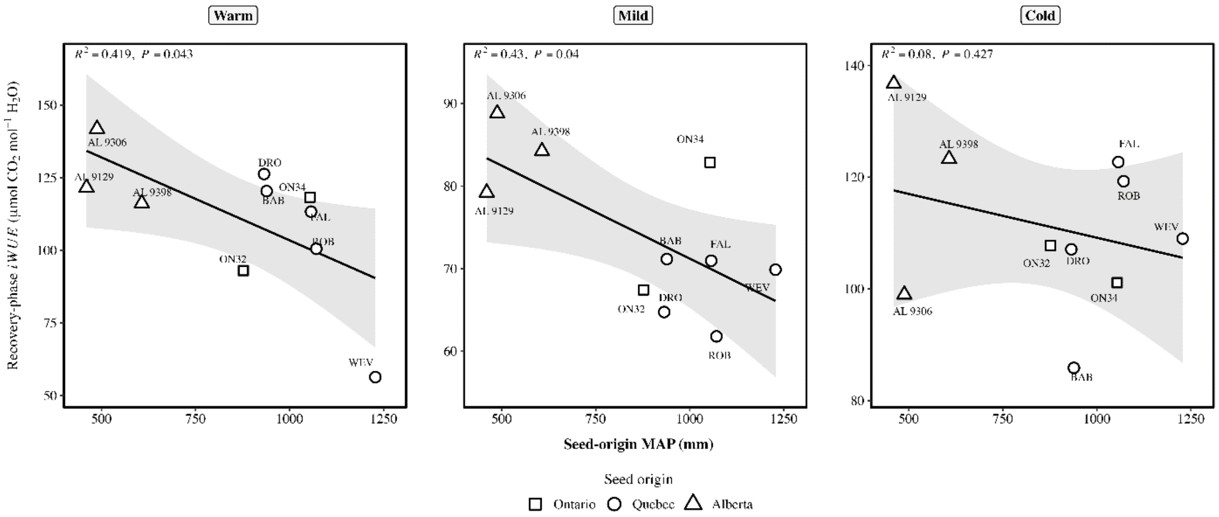



**Supplementary Figure S2**. Relationships between mean annual precipitation (MAP) at seed origin and recovery-phase intrinsic water-use efficiency (iWUE) following severe drought under three thermal regimes (Warm, Mild, and Cold). Points represent population means within each thermal regime, based on available recorded iWUE values without imputation. Solid lines show the linear regression fits, and shaded areas indicate 95% confidence intervals.

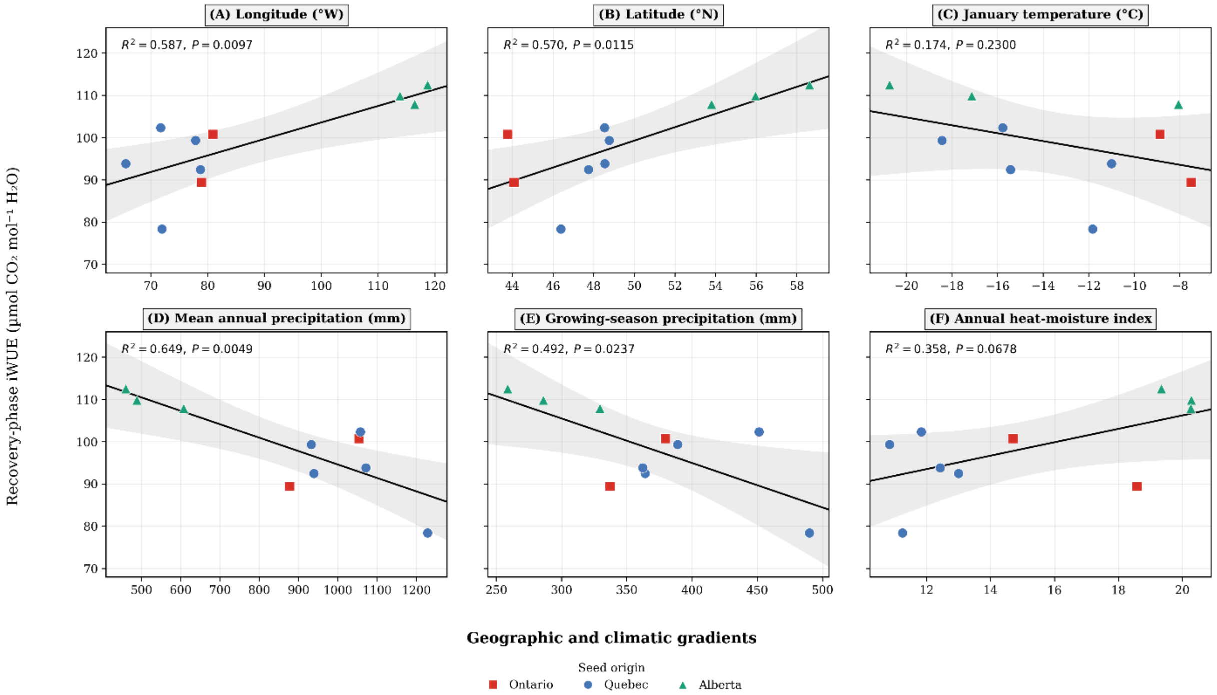


**Supplementary Figure S3.** Relationship between recovery-phase intrinsic water-use efficiency (iWUE) and geographic and climatic variables across all ten white spruce populations analyzed together. Population-level iWUE was calculated by first averaging observations within each thermal regime and then averaging the three thermal regime means with equal weight. Solid lines represent linear regression fits, and shaded areas indicate 95% confidence intervals.

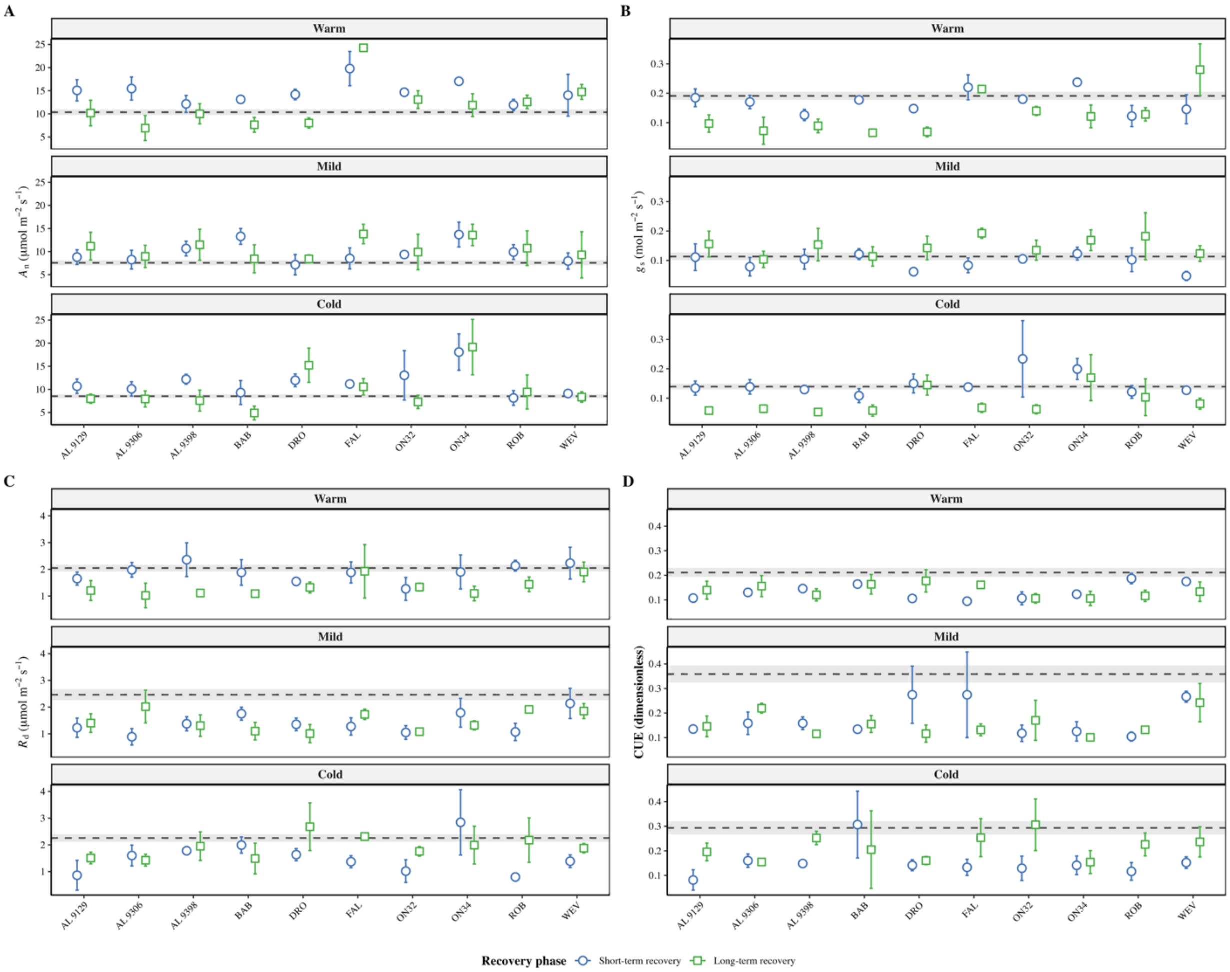


**Supplementary Figure S4.** Population-specific short- and long-term physiological recovery following severe drought in white spruce. Recovery responses are shown across Warm, Mild, and Cold thermal regimes for: (A) net photosynthesis ($A_n$); (B) stomatal conductance ($g_s$); (C) dark respiration (*Rd*; expressed as a positive respiration magnitude); and (D) carbon use efficiency. Points represent population means ±SEM; means based on a single observation are shown without error bars. Dashed lines and grey bands indicate the mean ±SEM of the well-watered reference plants measured during the 2022 stress phase within each thermal regime.
